# Dubermatinib radiosensitises tumour models through AXL-independent AURKB inhibition in a p53-dependent manner

**DOI:** 10.64898/2026.12.17.774269

**Authors:** Cristina Garnés-García, Pablo Fernández-Aroca, Diego M. Fernández-Aroca, José Antonio Encinar, Natalia García-Flores, Sebastia Sabater, Ignacio Andrés, Rafael Colmenares-Fernández, Juan Trujillo-García, Jaime Jiménez-Suárez, Borja Belandia, Francisco J. Cimas, Nils Cordes, Guillermo de Cárcer, María José Ruiz-Hidalgo, Antonio Barbáchano, Asunción Fernández-Barral, Ricardo Sánchez-Prieto

**Author notes:** Correspondence should be addressed to: Ricardo Sánchez Prieto, Ph.D (Instituto de Investigaciones Biomédicas Sols-Morreale). These authors contributed equally to this work (Pablo Fernández-Aroca, Diego M. Fernández-Aroca).

## Abstract

Dubermatinib (TP-0903) is a clinical-stage inhibitor developed against AXL. Whether it modifies the cellular response to ionising radiation, and through which target, is unknown. Here we show that dubermatinib is a potent radiosensitiser whose activity tracks with *TP53* status rather than tumour type. Dubermatinib reduced the surviving fraction at 2 Gy from 0.76 to 0.43 in *TP53* wild-type colorectal HCT 116 cells and from 0.66 to 0.39 in lung A549 cells, while leaving *TP53*-mutant HT-29 and *TP53*-null H1299 cells, of the same two tissue origins, unaffected. shRNA-mediated AXL depletion did not abolish radiosensitisation, and neither the early DNA damage response nor the candidate off-target CDK7 was involved. Instead, dubermatinib produced an Aurora kinase B (AURKB) phenotype: G2/M arrest with polyploidy, loss of histone H3 phosphorylation with preserved phosphorylation of the AURKA substrate Merlin, and radiosensitisation quantitatively indistinguishable from the selective AURKB inhibitor barasertib. Using isogenic HCT 116 p53+/+ and p53−/− cells and *TP53* silencing in A549, we establish that functional p53 is required. Dubermatinib raised p53 protein without altering *TP53* mRNA, consistent with relief of AURKB-dependent p53 turnover. Activity was retained in an HCT 116 model of acquired radioresistance, in three-dimensional culture and in patient-derived colorectal organoids, where radiosensitisation was confined to the *TP53* wild-type lines. Dubermatinib therefore behaves as an AURKB-directed rather than an AXL-directed radiosensitiser, and *TP53* status is a candidate biomarker for selecting patients for its combination with radiotherapy.

**Highlights:**

- Dubermatinib promotes radiosensitivity through an AXL-independent mechanism.
- AURKB inhibition is sufficient to reproduce dubermatinib-induced radiosensitisation.
- Functional p53 is required for dubermatinib associated radiosensitivity, making TP53 a biomarker.
- Dubermatinib radiosensitises radioresistant cells, 3D cultures and organoids.
- Our Findings support clinical evaluation of dubermatinib as a radiosensitiser.

## 1. Introduction

The TAM family of receptor tyrosine kinases has emerged as a novel and promising target in cancer therapy [1]. Among its three main members (TYRO3, AXL and MERTK) a growing interest has been focused on AXL due to its implication in cancer biology [2]. Upon activation by its ligand, growth arrest-specific protein 6, AXL triggers downstream signalling pathways, such as PI3K/AKT, MAPK/ERK or NF-κB, promoting cell proliferation, survival, migration, invasion or epithelial-to-mesenchymal transition among other processes [3,4]. Increasing evidence positions AXL as a key mediator in cancer therapy, with implications from conventional chemotherapy, immunotherapy [5,6] to targeted therapies, including those directed against EGFR [7], c-Met [8] or HER2 [9].Therefore, AXL has also become an attractive therapeutic target, leading to the development of several inhibitors [10], some of them under clinical consideration [11]. Among these, dubermatinib (TP-0903), a type I ATP competitive inhibitor [12], has shown promising preclinical activity [8,13–15] and is currently under clinical evaluation (e.g,. NCT03013998, NCT02729298). Although dubermatinib was initially developed as a selective AXL inhibitor, subsequent kinase profiling has revealed a broader inhibitory spectrum, targeting multiple kinases that affect several key biological process such as cell cycle regulation or DNA damage [13]. Indeed, inhibition of several of these kinases are in the same range as, or below, the concentration required for AXL inhibition [16]. These findings suggest that the biological activity of dubermatinib may extend beyond AXL inhibition, potentially influencing additional cellular processes relevant to tumour biology and therapeutic response. Despite the promising antitumour activity of dubermatinib, its potential combination with radiotherapy has not yet been investigated. In this regard, AXL has been related to key processes in the cellular response to ionising radiation (IR), including DNA damage repair and REDOX response [6,17]. However, given the multikinase inhibitory profile of dubermatinib, its radiosensitising potential may not be restricted to AXL inhibition alone.

Against this background, the present study was designed to investigate the potential use of dubermatinib as a radiosensitising agent. Our results demonstrate that dubermatinib enhances radiosensitivity through in an AXL-independent manner, involving direct inhibition of Aurora kinase B (AURKB), as supported by genetic and pharmacological approaches, together with *in silico* analyses. Furthermore, we show that this radiosensitising effect is critically dependent on *TP53* status, as demonstrated using multiple cell line models and gene-silencing strategies. Importantly, this radiosensitising activity was retained in radioresistant models and was further validated in three-dimensional (3D) cell cultures and patient-derived tumour organoids (PDTO), providing a strong preclinical rationale for the future clinical evaluation of dubermatinib in combination with radiotherapy.

## 2. Materials and methods

Detailed materials and methods are provided in Supplementary Information 1.

## 3. Results

### 3.1 Dubermatinib promotes radiosensitivity in HCT 116 and A549, but not in HT-29 or H1299 cells

To evaluate the role of dubermatinib as a radiosensitising agent, we exposed several cell lines to IR, with or without pre-incubation (24 hours) with 10 nM dubermatinib, a dose previously reported in the literature and reduced viability by less than 25 % in all lines tested (Supplementary Fig. 1). As shown in Fig. 1A, dubermatinib markedly enhanced radiosensitivity in *TP53* wild-type (WT) colorectal HCT 116 cells with an equivalent effect in *TP53* WT lung A549 cells (Supplementary Fig. 2A).In contrast, no radiosensitising effect was observed in *TP53*-mutant HT-29 (Fig. 1B) or *TP53*-null H1299 cells (Supplementary Fig. 2B). Next, we investigated the mechanism of cell death associated with dubermatinib-mediated radiosensitisation. Cells were treated as described above, and apoptosis was evaluated 48 hours post-IR. A clear potentiation of radiation-induced apoptosis was observed in HCT 116 (Fig. 1C) and A549 (Supplementary Fig. 2C), exceeding the response elicited by either treatment alone, whereas no significant effect was detected in HT-29 (Fig. 1D) or H1299 (Supplementary Fig. 2D).

**Figure 1.**
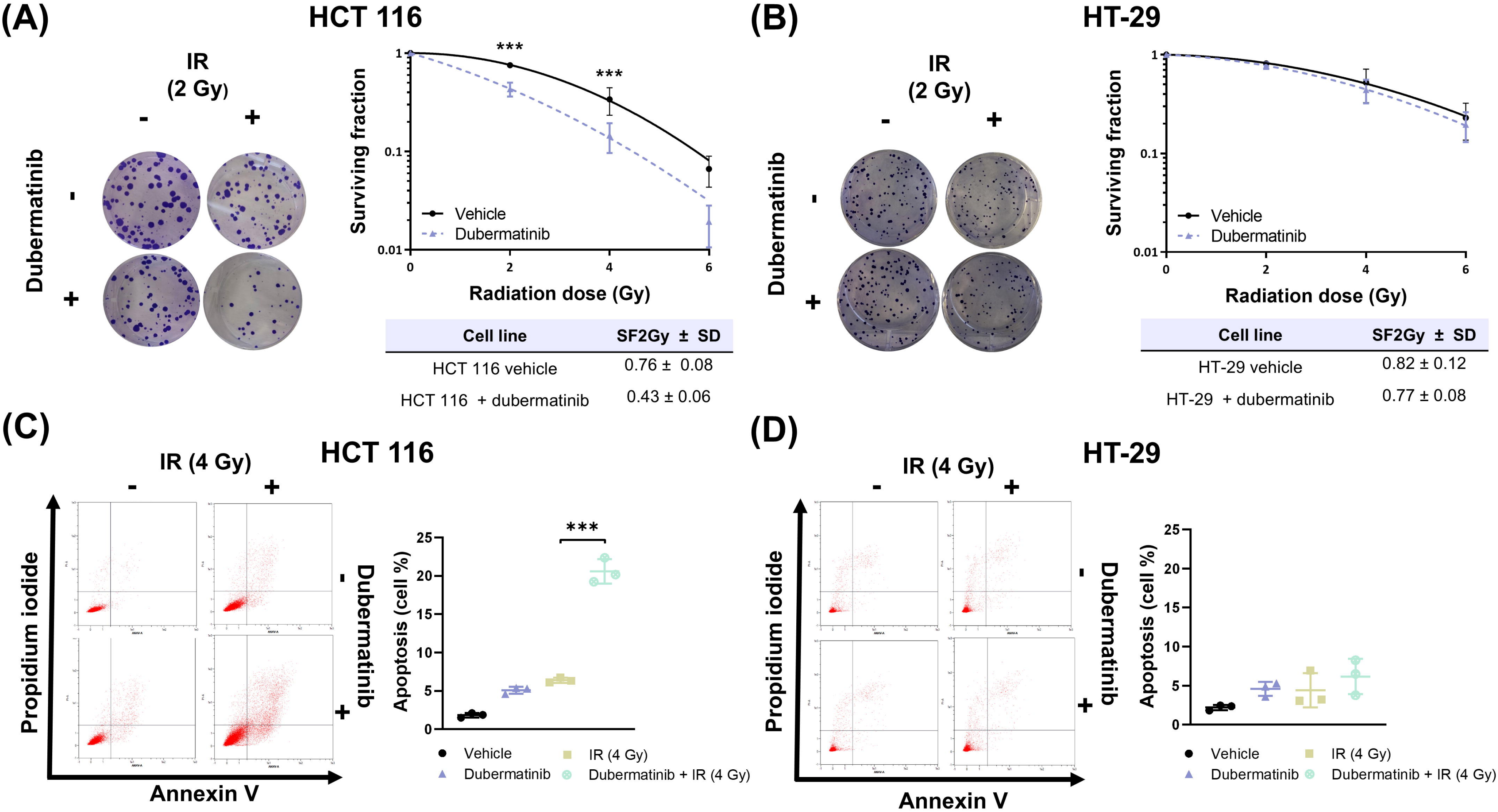
Dubermatinib promotes radiosensitivity through apoptosis in HCT 116 but not in HT-29 cell line. (A) Clonogenic assay for HCT 116 cells. Cells were plated and 24 h later exposed to vehicle (DMSO) or dubermatinib (10 nM) for an additional 24 h. Then, cells were exposed to the indicated doses of X-rays, and the media was immediately replaced. Left panel: Representative images of colonies in a single well (out of three analysed per condition) at 2 Gy X-rays. Top right panel: Surviving fraction normalised to respective unirradiated controls. Curves were fitted using linear-quadratic model. Bottom right panel: surviving fraction at 2 Gy (SF2Gy) ± SD. Graphics show the average from at least three independent experiments performed in triplicate cultures. (B) Same as in (A) for HT-29 cells. The two-way ANOVA followed by Bonferroni´s multiple comparison test was used to assess statistical significance. (C) Left panel: Representative flow cytometry dot plots (Annexin V/Propidium Iodide staining) of apoptosis induction 48 h post-IR (4 Gy) in HCT 116 cells pretreated with vehicle (DMSO) or dubermatinib (10 nM) for 24 h prior to irradiation. Right panel: Quantification of the percentage of apoptotic cells from three independent experiments. Statistical significance was assessed by unpaired Student’s t-test. (D) Same as in (C) for HT-29 cells. Error bars denote standard deviation (SD). Statistical significance is indicated as follows: *** *p* < 0.001.

In summary, these experiments demonstrate that dubermatinib is a potent and novel radiosensitiser, although its efficacy segregates with *TP53* status rather than with tumour type.

### 3.2 Dubermatinib promotes radiosensitivity in an AXL-independent manner

Given that dubermatinib is known as an AXL inhibitor, we assessed AXL expression levels in our experimental models at both the RNA and protein levels, showing a lack of correlation between AXL expression and the radiosensitising response (Fig. 2A). To further investigate the role of AXL, we employed a genetic approach using specific shRNAs to knock down AXL in HCT 116 and A549 cells, chosen as representative models of dubermatinib-induced radiosensitisation. Efficient AXL depletion was confirmed by qRT-PCR and western blotting (Fig. 2B and C). Interestingly, in HCT 116 cells, dubermatinib retained its radiosensitising activity irrespective of AXL status, lowering SF2Gy from 0.65 to 0.29 in empty-vector cells, from 0.64 to 0.30 in sh-AXL-1 cells and from 0.55 to 0.28 in sh-AXL-2 cells (Fig. 2D). Equivalent results were obtained in A549 cells, in which SF2Gy fell from 0.72 to 0.46 in empty-vector cells, from 0.50 to 0.34 in sh-AXL-1 cells and from 0.50 to 0.30 in sh-AXL-2 cells (Fig. 2E). Of note, AXL depletion alone lowered the baseline SF2Gy in A549 cells, in keeping with the reported contribution of AXL to radioresistance and confirming that the knockdown was functionally effective in this model; nevertheless, dubermatinib produced a comparable further reduction in surviving fraction in both control and AXL-depleted cells. Together, these findings indicate that AXL is not the target responsible for dubermatinib-induced radiosensitisation. Together, these findings indicate that AXL is not the primary target responsible for dubermatinib-induced radiosensitisation

**Figure 2.**
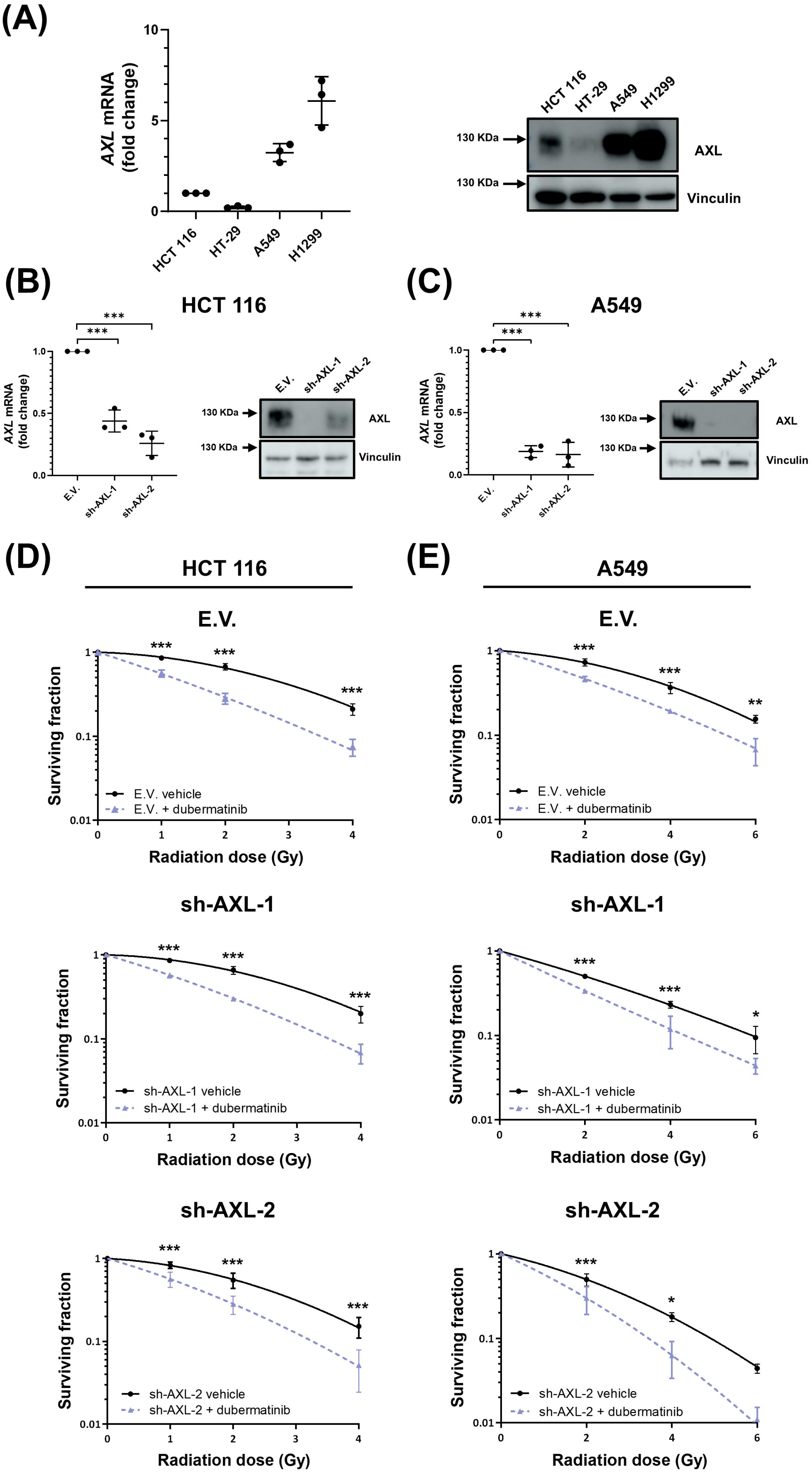
AXL is not required for dubermatinib-associated radiosensitivity. (A) AXL expression levels were evaluated by RT-qPCR in HCT 116, HT-29, A549, and H1299 cell lines using GAPDH as an endogenous control (left panel, average of three independent experiments) and by Western blot using vinculin as a loading control (right panel, representative experiment out of 3). (B) HCT 116 and (C) A549 cells were infected with lentiviruses carrying empty vector (E.V.) or shRNA targeting AXL (sh-AXL-1 and sh-AXL-2). Selected pools were evaluated by RT-qPCR using GAPDH as an endogenous control (left panel, average of three independent infections performed in triplicate) and by Western blot (right panel) using vinculin as a loading control (representative experiment out of 3). (D) HCT 116 and A549 (E) cells infected with lentiviruses carrying E.V., sh-AXL-1, or sh-AXL-2 were plated and 24 h later exposed to vehicle (DMSO) or dubermatinib (10 nM) for an additional 24 h. Then, cells were exposed to the indicated doses of X-rays, and media was immediately replaced. Surviving fractions were normalised to respective unirradiated controls. Curves were fitted using a linear-quadratic model. Graphs represent the average of three independent experiments performed (one per infection) in triplicate cultures. Statistical significance was assessed by two-way ANOVA followed by Bonferroni’s multiple comparison test. Error bars denote standard deviation (SD). Statistical significance is indicated as follows: * *p* < 0.05,** *p* < 0.01 and *** *p* < 0.001.

### 3.3 Dubermatinib does not modulate the early DNA damage response, and CDK7 is dispensable

We next asked whether more conventional radiosensitising mechanisms could account for the effect. First, we analysed the DNA damage response by evaluating. phosphorylation of H2AX and KAP1. As shown in Supplementary Figures 3A and 3B, no significant changes were observed following 24 hours of pretreatment. Accordingly, alkaline comet assays were performed under identical conditions and confirmed the absence of early DNA damage response modulation by dubermatinib (Supplementary Fig. 3C). Furthermore, we explored other potential targets of dubermatinib such as CDK7 [13] which has been related to DNA damage [18]. Using a similar shRNA-mediated knockdown strategy, we found that CDK7 interference did not affect dubermatinib’s radiosensitising efficacy (Supplementary Fig. 4).

### 3.4 Radiosensitisation by dubermatinib reproduces selective Aurora kinase B inhibition

Having ruled out AXL as the primary mediator of dubermatinib-induced radiosensitivity, we adopted a broader approach by analysing the transcriptomic alterations induced by dubermatinib treatment (10 nM, 24 h). RNA-seq differential expression analysis revealed substantial changes in gene expression in HCT 116 cells, including the upregulation of 338 genes and the downregulation of 355 genes (Fig. 3A). We next performed functional enrichment analyses, including over-representation analysis (ORA) of DEGs against the KEGG pathway database and Gene Set Enrichment Analysis (GSEA) using the MSigDB Hallmark gene set collection, which identified significant deregulation of multiple pathways (Fig. 3B and 3C). Two major conclusions emerged from these analyses. First, the p53 signalling pathway was markedly upregulated (Fig. 3D and 3E), consistent with our previous observations that dubermatinib enhances radiosensitivity in p53-proficient models such as HCT 116 and A549 cells. Second, dubermatinib significantly affected cell cycle regulation, with a particularly strong impact on G2/M phase-associated pathway (Fig. 3D and 3E).

**Figure 3.**
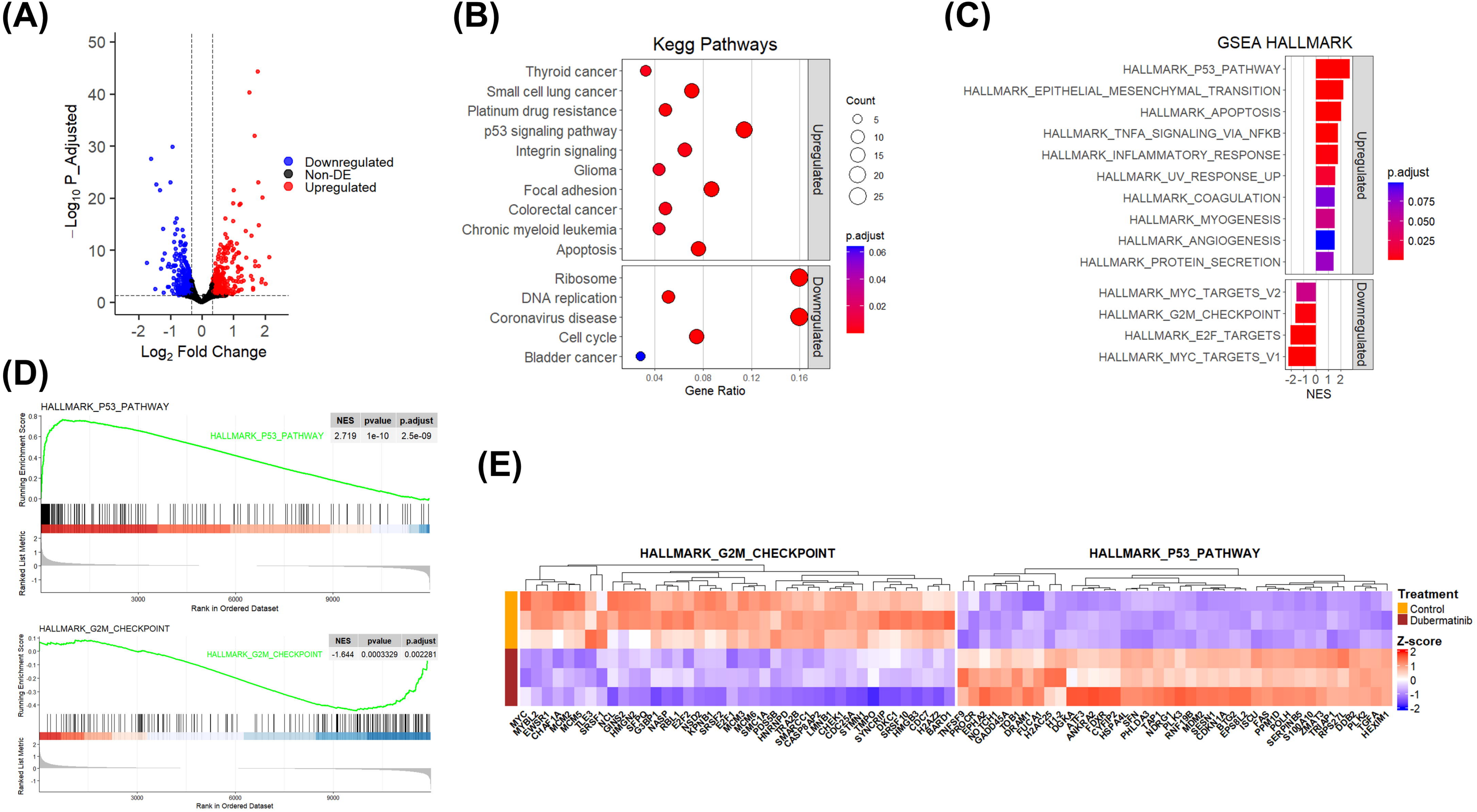
Transcriptomic profiling shows p53 pathway activation and repression of G2/M pathway by dubermatinib in HCT 116 cells. HCT 116 cells were treated with vehicle (DMSO) or 10 nM dubermatinib for 24 h and gene expression was profiled by RNA-seq. (A) Volcano plot showing the effect of dubermatinib on gene expression (log2 fold change) and the −log10 adjusted p-value. Genes are represented as dots and the colour indicates the effect of dubermatinib: red, upregulated genes (n = 338); blue, downregulated genes (n = 355); black, non-differentially expressed genes (Non-DE). Differentially expressed genes were defined as those showing adjusted p-value < 0.05 and |log2 fold change| > 0.5. (B) Dot plots of KEGG pathways significantly over-represented among genes up- or downregulated by dubermatinib; the 10 most significant pathways per direction are shown. (C) Bars Plot of Gene Set Enrichment Analysis (GSEA) of the MSigDB Hallmark collection. Bars show the Normalized Enrichment Score (NES) of enriched gene sets (adjusted p-value < 0.05). (D) GSEA enrichment plots for the HALLMARK_P53_PATHWAY and HALLMARK_G2M_CHECKPOINT gene sets. (E) Heatmap showing the expression of leading-edge genes from the HALLMARK_G2M_CHECKPOINT and HALLMARK_P53_PATHWAY gene sets in control (orange) and dubermatinib (brown) samples. Each row represents an individual sample, each column a gene and the colour indicates the z-score.

A transcriptional signature combining p53 pathway activation with G2/M repression is characteristic of mitotic kinase inhibition and, together with the published multikinase profile of dubermatinib [13,19,20] directed our attention to the Aurora kinases family. We therefore analysed DNA content in HCT 116 cells by flow cytometry. Dubermatinib markedly reduced the proportion of cells with 2C DNA content and led to an accumulation of cells with 4C and ≥8C DNA content (Fig. 4A). This was consistent with cells progressing through S phase but failing to complete cytokinesis, which led to endoreduplication and polyploidy, a hallmark of Aurora B inhibition [21].

**Figure 4.**
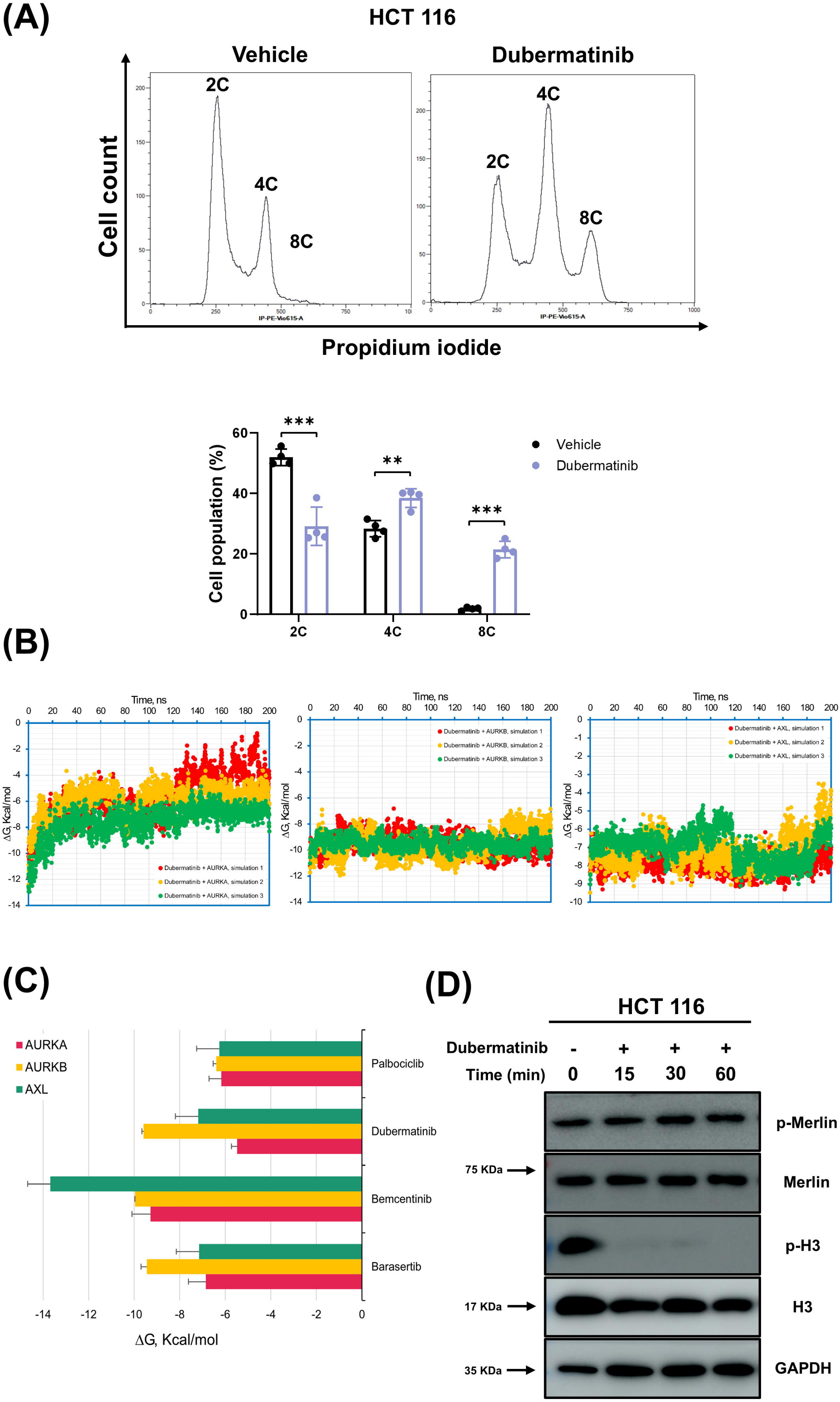
Dubermatinib induces G2/M arrest and polyploid population through selective inhibition of Aurora Kinase B. (A) Upper panel: Image of a representative cell cycle profile in HCT 116 cells. Cell cycle was evaluated by flow cytometry in the presence of vehicle (DMSO) or dubermatinib (10 nM) after 24 h. Lower panel: Stacked bar graph showing the average of three independent experiments representing the percentage of population in the different phases of the cell cycle. Error bars denote SD. The two-way ANOVA followed by Bonferroni´s multiple comparison test was used to assess statistical significance. (B) Molecular dynamics simulations of Aurora kinase A–, Aurora kinase B–, and AXL kinase–dubermatinib complexes. Binding free energy (ΔG, kcal/mol) estimated from 2,000 snapshots collected during 200 ns molecular dynamics (MD) simulations of each protein–inhibitor complex (AURKA, left; AURKB, middle; AXL, right) with dubermatinib bound to the ATP-binding site. Data are shown for three independent MD trajectories (simulations 1–3 in red, yellow, and green, respectively). Binding energies calculated by YASARA, where positive values denote stronger binding, are displayed with an inverted sign (more negative = more favorable) to follow the standard thermodynamic convention. **(C**) Comparison of mean binding free energies across kinase–inhibitor complexes. Binding free energy (ΔG, kcal/mol) values for palbociclib, dubermatinib, bemcentinib, and barasertib bound to AURKA (red), AURKB (yellow), and AXL (green) are presented as the mean ΔG±SD over three independent 200 ns MD trajectories (following the same inverted YASARA sign convention). (D) Merlin and Histone 3 (H3) phosphorylation was evaluated in HCT 116 cells in the presence (+) or absence (-) of dubermatinib (10 nM) by Western blot at indicated time points after treatment. Total Merlin, H3 and GAPDH were used as loading controls. Protein extracts were blotted against the indicated antibodies. Image shows a representative experiment out of 3, with nearly identical results. Statistical significance is indicated as follows: \*\**p* < 0.01 and \*\*\**p* < 0.001.

To explore which Aurora kinase might be engaged by dubermatinib, molecular docking and molecular dynamics simulations were performed with AURKA, AURKB, the best charatarized members [22] and AXL with ligands docked to the ATP-binding site (Figure 4B, C). Three reference inhibitors of established selectivity were analyzed in parallel (Fig. 4C; individual trajectories not shown). Palbociclib showed weak predicted binding to AURKA, AURKB, and AXL; bemcentinib showed the most favorable predicted interaction with AXL (ΔG ≈ −13.7 kcal/mol), together with appreciable binding to AURKB (ΔG ≈ −10.0 kcal/mol); and barasertib preferentially bound AURKB (ΔG ≈ −9.4 kcal/mol). For dubermatinib, AURKB was the most favorable target among the kinases tested (ΔG ≈ −9.6 kcal/mol), compared with AXL (ΔG ≈ −7.1 kcal/mol) and AURKA (ΔG ≈ −5.5 kcal/mol). However, this ranking does not recapitulate the nanomolar affinities reported for dubermatinib against AXL and AURKA in biochemical and binding assays [13,16]. Furthermore, the AURKA (and, to a lesser extent, AXL) complexes exhibited structural instability in some simulation replicas (Fig. 4B). These simulations were therefore used solely to generate the hypothesis that AURKB is a plausible binding partner, which we tested experimentally by examining the phosphorylation of known Aurora kinase substrates: Merlin (Ser518), an AURKA substrate [23]. and histone H3 (Ser10), a canonical AURKB substrate [24]. As shown in Figure 4D, dubermatinib did not alter Merlin phosphorylation but markedly decreased histone H3 phosphorylation in HCT 116 cells, with similar results observed in A549 cells (Supplementary Fig. 5). Notably, AURKB depletion alone markedly reduced cell proliferation and induced apoptosis (Supplementary Fig. 6), precluding the use of clonogenic assays to formally test whether AURKB abrogation mediates dubermatinib-induced radiosensitization. In the absence of a viable genetic approach, we performed pharmacological phenocopy experiments using the well-characterized selective AURKB inhibitor barasertib [25]. Barasertib reproduced the effects of dubermatinib, inducing G2/M arrest and polyploidy (Supplementary Fig. 7A), inhibiting histone H3 phosphorylation (Supplementary Fig. 7B), and enhancing radiosensitivity in both HCT 116 (Supplementary Fig. 7C) and A549 cells. (Supplementary Fig. 8).

Collectively, these data establish that selective AURKB inhibition is sufficient to reproduce both the mitotic phenotype and the radiosensitisation elicited by dubermatinib.

### 3.5 Functional p53 is required for dubermatinib-associated radiosensitivity

Our initial observations across cell lines with differing *TP53* status, together with the RNA-seq data, pointed to a predominant role for p53 in the radiosensitising effect of dubermatinib. To clarify the potential involvement of *TP53*, we used the isogenic HCT 116 p53+/+ and p53−/− cell models [26]. Whereas dubermatinib significantly decreases SF2Gy in p53-proficient cells, p53-null cells were not significantly radiosensitised (Fig. 5A). This was further supported by a diminished induction of apoptosis in response to the combined treatment in the absence of functional p53 (Fig.5B). Silencing TP53 in A549 cells reproduced this result (Fig. 5C-E). To define the transcriptional correlate of this requirement, we profiled HCT 116 p53+/+ and p53−/− cell models in response to dubermatinib, revealing that it induces broader transcriptomic reprogramming in a p53 wt context (Supplementary Fig. 9 A-B). As expected, deregulation of the p53 pathway was only found in p53 +/+ cells, and interestingly, only this model exhibited alterations in apoptosis and cell cycle pathways following dubermatinib treatment (Supplementary Fig. 9 C-D), supporting a p53-dependent effect. Other pathways, such as focal adhesion, were affected in both genotypes, suggesting that certain transcriptional effects of dubermatinib are independent of the functional status of p53. We next asked whether dubermatinib alters p53 itself, given that AURKB phosphorylates p53 and promotes its degradation [27]. Consistent with this previous work, dubermatinib increased p53 protein levels in HCT 116 cells without changes in *TP53* mRNA or in the global ubiquitination pattern (Supplementary Fig. 10), indicating post-translational stabilisation. Together with the requirement for functional p53 shown above, these observations link AURKB inhibition to p53 stabilisation and enhanced radiation-induced cell death.

**Figure 5.**
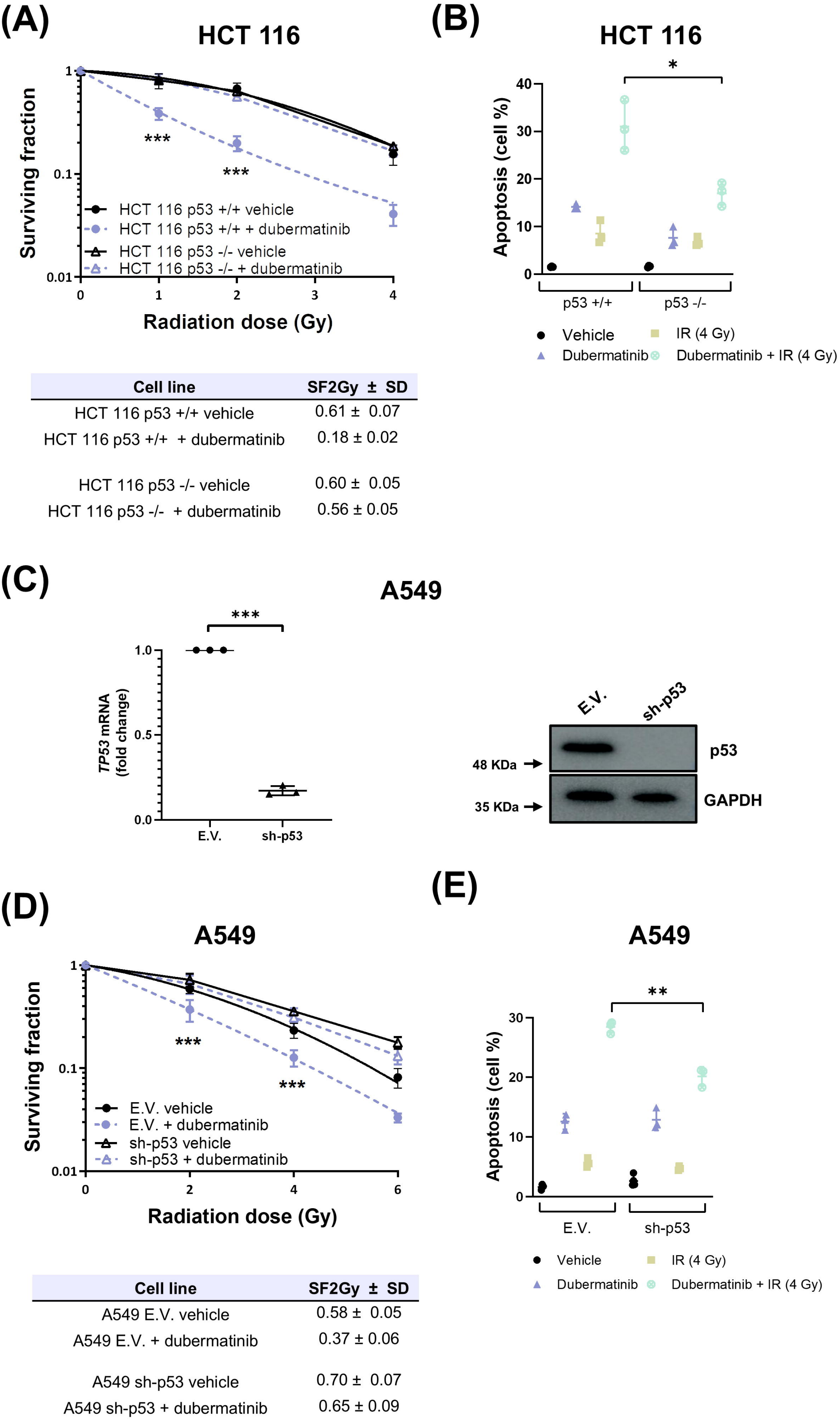
p53 functionality is required for dubermatinib associated radiosensitivity. (A) HCT 116 p53+/+ and HCT 116 p53-/- cells were pretreated with vehicle (DMSO) or dubermatinib (10 nM) for 24 h, exposed to the indicated doses of X-rays, and media was immediately replaced. Top graph: Surviving fraction normalised to respective unirradiated controls; survival curves were fitted using linear-quadratic model. Bottom table: Surviving fraction at 2 Gy (SF2Gy) ± SD. Statistical significance was assessed by two-way ANOVA followed by Bonferroni’s multiple comparison test. (B) Quantification of apoptotic cells evaluated by flow cytometry (Annexin V/PI staining). HCT 116 p53+/+ and p53-/- cells were pretreated with vehicle (DMSO) or dubermatinib (10 nM) for 24 h prior to X-ray irradiation (4 Gy), and apoptosis was evaluated 48 h post-IR. Graph shows individual data points representing the percentage of apoptotic cells from three independent experiments. Statistical significance was assessed by unpaired Student’s t-test. (C) A549 cells were infected with lentiviruses carrying empty vector (E.V.) or shRNA targeting *TP53* (sh-p53). Selected pools were evaluated by RT-qPCR using GAPDH as an endogenous control (left panel, average of three independent infections performed in triplicate) and by Western blot (right panel) using GAPDH as a loading control (representative experiment out of 3). (D) Same as in (A) for A549 cells infected with E.V. or sh-p53. (E) Same as in (B) for A549 E.V. and sh-p53 cells. Error bars denote standard deviation (SD). Statistical significance is indicated as follows: * *p* < 0.05, ** *p* < 0.01, *** *p* < 0.001.

### 3.6 Radiosensitising activity is retained in acquired radioresistance, 3D culture and patient-derived colorectal organoids

Finally, we extended our observations to clinically relevant and physiologically representative tumour contexts. Initially, we aimed to analyse the effect of dubermatinib in the context of acquired radioresistance. To this end, we generated a radioresistant HCT 116 subline by fractionated irradiation (4 Gy per week, 80 Gy cumulative) alongside a passage-matched, non-irradiated control (RR0). The resulting HCT 116-RR80 cells were clearly radioresistant (Fig. 6A), with no detectable change in IR-induced p53 or p21 accumulation (Fig. 6B); the mechanism of acquired resistance in this model was not investigated further. Importantly, HCT 116-RR80 cells retained both target engagement, measured as loss of histone H3 phosphorylation (Fig. 6C), and radiosensitisation by dubermatinib (Fig. 6D). Therefore, these data suggest that dubermatinib may hold therapeutic potential even in settings of acquired radioresistance.

**Figure 6.**
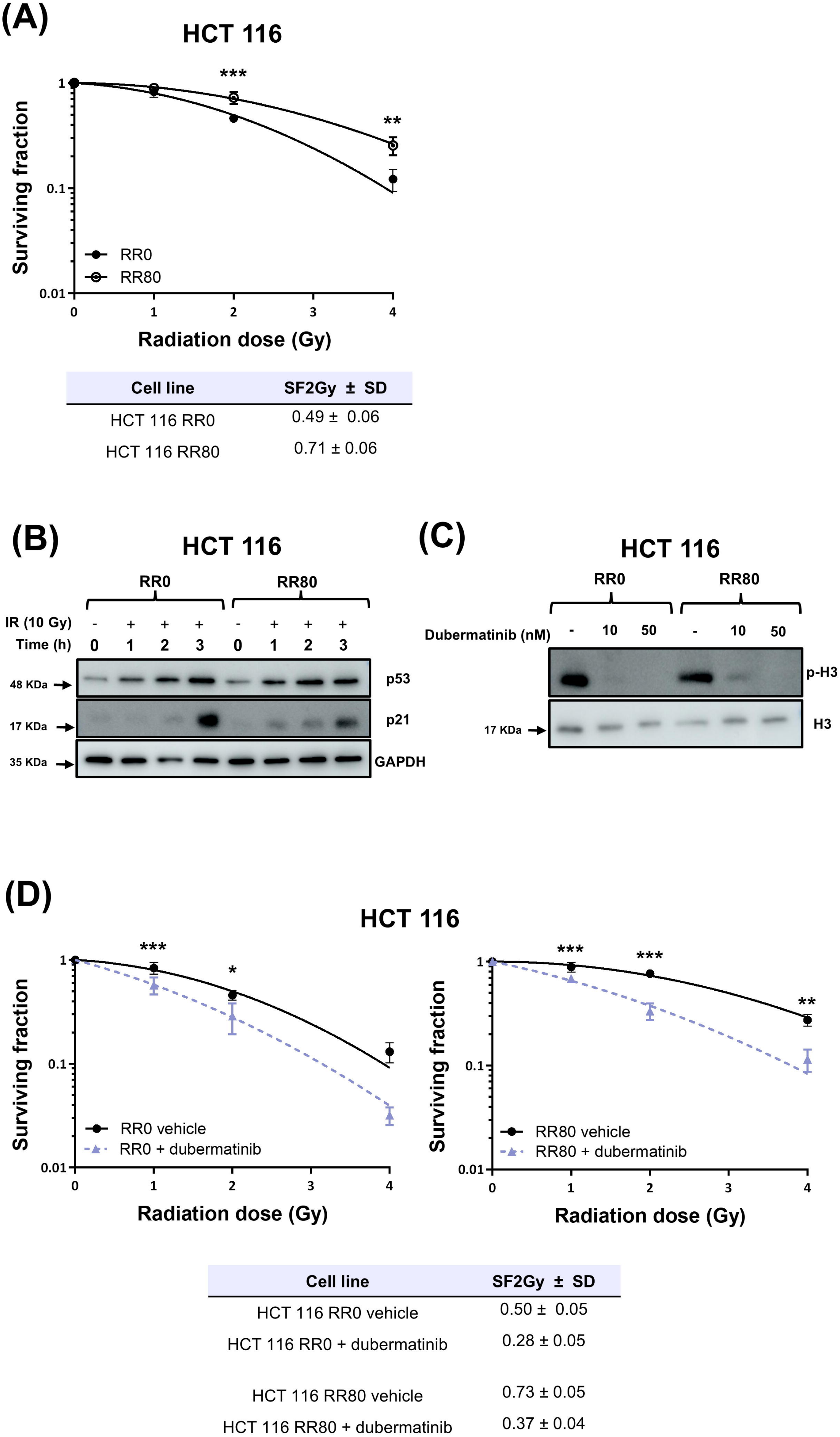
Dubermatinib promotes radiosensitivity in a radioresistant HCT 116 context. (A) Clonogenic assays for HCT 116 RR0 and RR80 were performed. Cells were plated and 24 h later exposed to the indicated doses of X-rays and immediately after media was replaced. Surviving fraction was normalised to respective unirradiated controls. Curves were fitted using linear-quadratic model. Error bars denote SD. The two-way ANOVA followed by Bonferroni´s multiple comparison test was used to assess statistical significance. (B) Western blot analysis of p53 and p21 protein expression in HCT 116 RR0 and RR80 cells following exposure to IR (10 Gy) at indicated time points after IR. GAPDH was used as a loading control. (C) Western blot analysis of phospho-Histone H3 (p-H3) levels in HCT 116 RR0 and RR80 cells treated with increasing concentrations of dubermatinib. Total histone H3 was used as a loading control. (D) Same as in (A) in HCT 116 RR0 (left panel) and RR80 (right panel) cells pretreated 24h prior to IR with vehicle (DMSO) or dubermatinib (10 nM) and then exposed to the indicated doses of X-rays. The two-way ANOVA followed by Bonferroni´s multiple comparison test was used to assess statistical significance. Statistical significance is indicated as follows: * *p*<0.05, \*\**p* < 0.01 and \*\*\**p* < 0.001.

Next, we investigated the effect of dubermatinib in 3D cultures, which better recapitulate tumour response to IR [28]. Because spheroids proved more sensitive to the compound than monolayers, lower concentrations (2.5 and 5 nM) were used in this setting. In this setting, HCT 116 3D cultures exhibited clear radiosensitisation in the presence of dubermatinib compared with either dubermatinib or irradiation alone (Fig. 7A), as indicated by viability assays. This was confirmed by 3D colony formation assays (Fig. 7B). In contrast, 3D cultures of HT-29 cells, which harbour mutant *TP53*, showed no radiosensitising effect upon dubermatinib treatment (Fig.7C and D). Overall, these experiments suggest that dubermatinib can promote radiosensitivity in a physiological context that better recapitulates tissue architecture.

**Figure 7.**
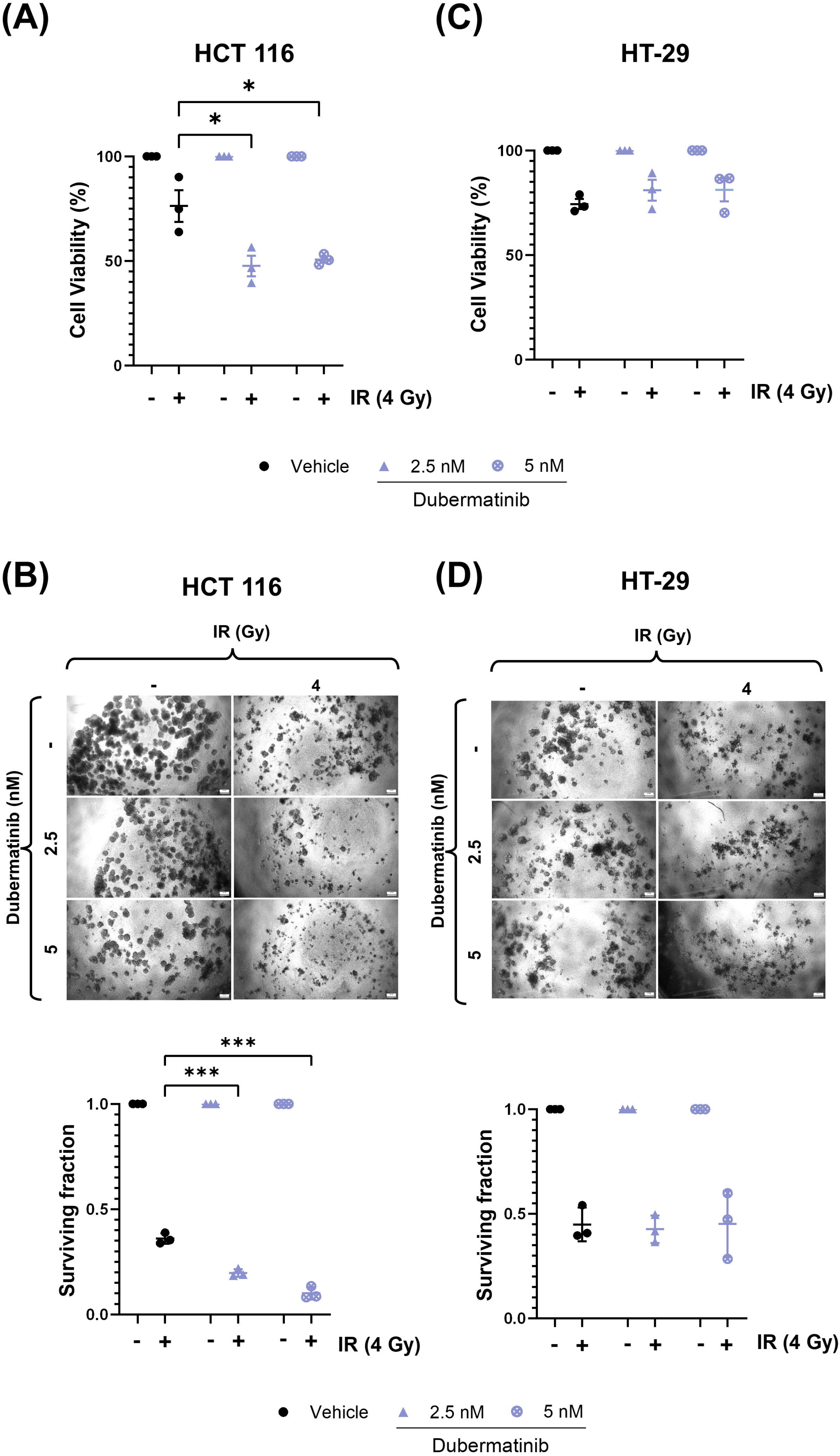
Dubermatinib promotes radiosensitivity in 3D cultures. (A) CellTiter-Glo 3D Cell Viability Assay for HCT 116 cells. Cells were plated and 24 h later treated with vehicle (DMSO) or dubermatinib (2.5 and 5 nM). After 24 h cells were exposed to IR (4 Gy X-rays) and viability was evaluated after 120 h. Bar graph represents the average of three independent experiments performed in triplicate cultures. Error bars mean SD. (B) HCT 116 3D colony formation assay. Cells were pretreated with vehicle (DMSO) or dubermatinib (2.5 and 5 nM) for 24h and exposure to IR (4 Gy X-rays). Images (upper panel) show an amplified field of one well. Scale bars represent 37 µm. Surviving fraction (lower panel) were evaluated based on colony counts from three independent experiments, each performed in triplicate. The surviving fraction was normalised to respective unirradiated controls. Error bars denote SD. (C) Same as in (A) for HT-29 cells. (D) Same as in (B) for HT-29 cells. The two-way ANOVA followed by Bonferroni´s multiple comparison test was used to assess statistical significance. The statistical significance of differences is as follows: * *p*<0.05 and \*\**p* < 0.01.

To further validate our observations in a more clinical setting, we challenged patient-derived colorectal tumoral organoids (PDTO) carrying WT (n = 2) or mutant (n = 2) *TP53* with 10 nM dubermatinib in combination with 4 Gy (Fig. 8A). The comparison between radiation alone and the combined treatment across the four PDTO is shown in Fig. 8B. In both *TP53* wild-type PDTO, dubermatinib enhanced the response to 4Gy exposure. By contrast, neither of the two *TP53*-mutant PDTO showed radiosensitisation, even showed a higher viability after irradiation in the presence of dubermatinib. Notably, dubermatinib alone reduced viability in both *TP53*-mutant PDTO (Supplementary Fig. 11), indicating that the absence of radiosensitisation was not due to a lack of drug activity in these models. Together with the isogenic HCT 116 and A549 models described above, these results support that dubermatinib-mediated radiosensitisation is associated with WTWT *TP53* status in colorectal PDTO.

**Figure 8.**
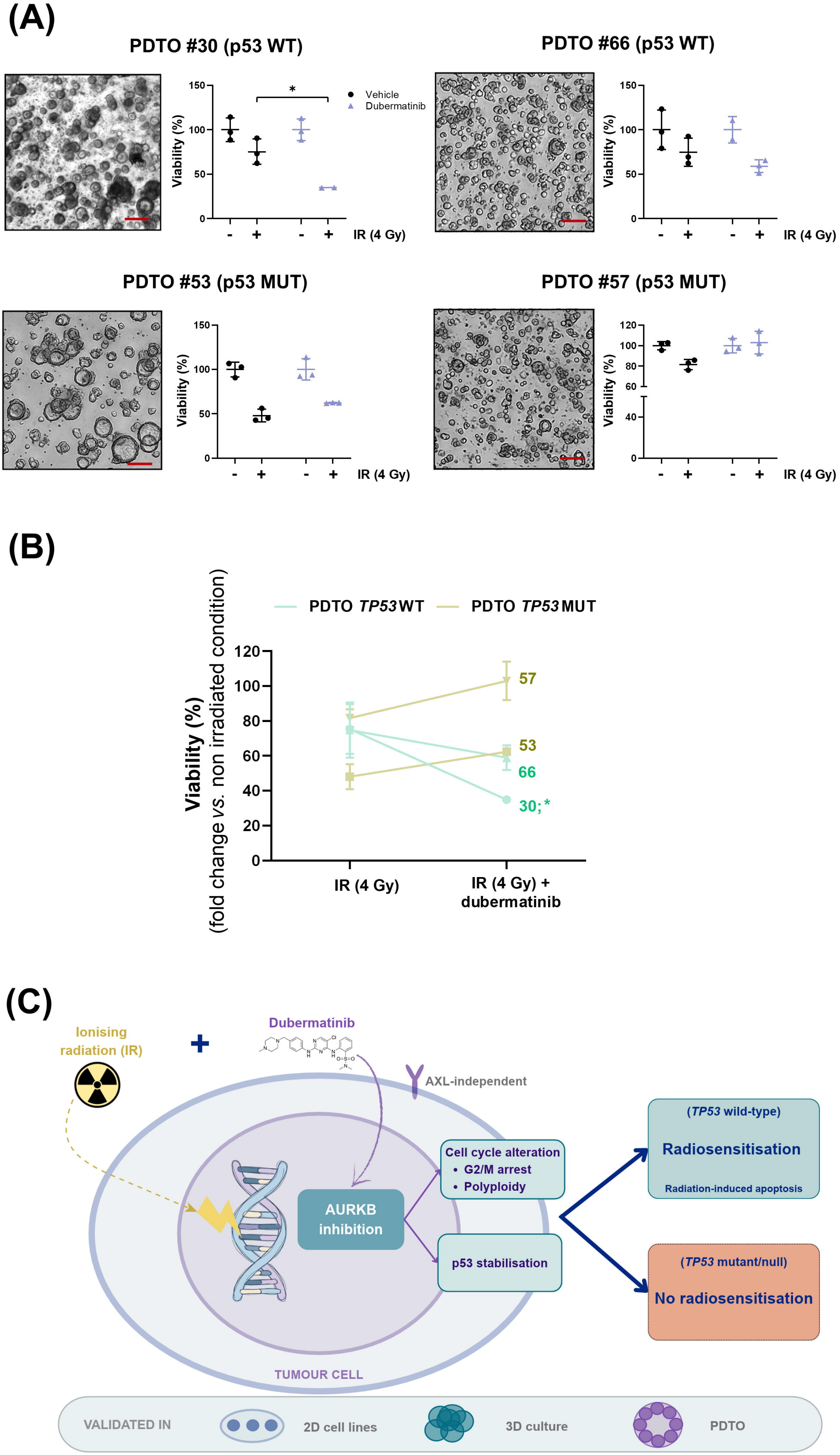
*TP53* status segregates the radiosensitising effect of dubermatinib in patient-derived colorectal cancer organoids. (A) Viability of *TP53* WT (#30 and #66) and *TP53*-mutant (#53 and #57) PDTO treated with vehicle (DMSO) or dubermatinib (10 nM) for 24 h and subsequently exposed to 0 or 4 Gy ionising radiation. Cell viability was measured 96 h after irradiation. For each treatment, viability after irradiation was normalised to the corresponding non-irradiated condition. Data represent mean ± SD of three technical replicates. The two-way ANOVA followed by Bonferroni´s multiple comparison test was used to assess statistical significance, \**p*< 0.05, Representative bright-field images of each PDTO are shown. Scale bar = 100 µm. (B) Comparison of the response to 4 Gy irradiation alone or in combination with dubermatinib across the four PDTO. Values correspond to fold change in viability upon irradiation in vehicle- and dubermatinib-treated PDTO. Green and yellow lines represent *TP53* WT and mutant PDTOs, respectively. (C) Graphical summary of the proposed mechanism underlying dubermatinib-associated radiosensitisation.

## 4. Discussion

A recurring problem in targeted oncology is that many compounds do not act through the single protein they were designed against. Systematic CRISPR-based re-evaluation of clinical-stage agents has shown that their nominal targets are often dispensable for proliferation and that drug efficacy persists after the target is deleted, meaning the cells are killed by something else entirely [29]. Importantly, the off-target activity is not necessarily the trivial promiscuity of a poor chemical probe, it can be the actual therapeutic mechanism, and sometimes a better one. Our findings are consistent with this concept, identifying dubermatinib as a novel radiosensitising agent whose activity is mediated by AURKB rather than by its original target, AXL[12].

AXL is increasingly recognised as a therapeutic target in cancer, with established roles in resistance mechanisms and tumour progression [4]. Indeed, AXL has been widely implicated in the DNA damage response across multiple tumour models [6]. Moreover, AXL activity has been directly linked to the cellular response to IR in triple-negative breast cancer, where it promotes a radioresistant phenotype [30], with similar findings reported in glioblastoma and head and neck cancer [31,32]. Notably, several of these reports draw their conclusions using the well-known AXL inhibitor bemcentinib [33]. However, our *in silico* data indicates that this compound is also capable of blocking AURKB. Therefore, although we acknowledge that AXL may well contribute to radioresistance in several experimental settings, the effects attributed to chemical AXL inhibitors should be reinterpreted with caution, since off-target effects on AURKB may confound the results. We therefore addressed this potential confounder directly in our own system. Dubermatinib binds AXL with a KD of 8.2 nM [13] yet complete blockade of AXL pathway output requires substantially higher concentrations, with an EC50 of 222 nM for growth arrest-specific protein 6-induced AXL phosphorylation in PSN-1 cells [16]. Such concentrations are incompatible with radiobiological assays in our models. Pharmacological approaches alone cannot therefore unambiguously resolve AXL dependence within this window, and we addressed the question genetically. shRNA-mediated AXL knockdown in two independent models did not abolish the radiosensitising effect of dubermatinib, dissociating AXL from the radiosensitising phenotype associated with this compound.

Having excluded AXL as the mediator of this effect, the question remained which of the kinases inhibited by dubermatinib accounts for radiosensitisation. Our data strongly suggest that the principal target of dubermatinib in our experimental setting is AURKB. Dubermatinib has previously been described as a multikinase inhibitor with activity against several cell cycle kinases including members of the Aurora kinase family A and B [13]. Notably, a prior study in neuroblastoma attributed the therapeutic activity of dubermatinib to inhibition of AURKA [19] and also more recently in myelodysplastic syndrome [20]. Our *in silico* analysis predicts a stronger affinity of dubermatinib for AURKB, which we validated using biochemical assays with well-known substrates for AURKA and AURKB. In contrast, previous studies relied primarily on monitoring histone H3 phosphorylation, the canonical mitotic substrate of AURKB *in vivo*. However, AURKA can also phosphorylate histone H3 in cell-free biochemical assays, rendering this readout unreliable for distinguishing AURKA from AURKB selective inhibition [24,34]. We instead used Merlin phosphorylation as a more specific readout of AURKA activity [23,24], which remained unaltered in the presence of dubermatinib. Further supporting our conclusions, inhibition of AURKB with the selective inhibitor barasertib [25] phenocopied the effects of dubermatinib including its radiosensitising activity, in agreement with previous reports [35–37]. It is also worth noting that some of the therapeutic benefits previously attributed to AXL inhibition using dubermatinib should be reconsidered in light of its effects on AURKB. This may be the case in pancreatic cancer [15], a tumour type in which AURKB activity has also been implicated [38].

In addition to AURKB, our results highlight the critical role of *TP53* in mediating the response to combination therapy with IR and dubermatinib. This finding aligns with other radiosensitisation strategies involving kinase inhibitors, including dinaciclib and palbociclib [39,40],for which p53 activity is required for full radiosensitisation. No previous reports have described a relationship between dubermatinib and *TP53* to the best of our knowledge. In this sense, our observation reinforces the notion that AURKB is the main target of dubermatinib, given the established connection between AURKB and p53 [27,41]. Consistently, cells lacking functional p53 (HT-29, H1299 or HCT 116 p53 −/−) failed to show dubermatinib-induced radiosensitisation, indicating that *TP53* status could serve as a predictive biomarker to guide patient selection for future combination therapy with dubermatinib and radiotherapy. Interestingly, other reports also supported p53 independent roles for AURKB including the response to IR [42], however, those studies were based on the use of barasertib. Therefore, this apparent discrepancy with our own results may reflect differences in the specific downstream pathways engaged by each inhibitor and warrants further investigation. Nonetheless, our observations support a definite role for p53 in the radiosensitising effect of dubermatinib, as confirmed by genetic approaches. However, other effects, such as failed cytokinesis and the subsequent induction of cell death in response to AURKB inhibition, could occur in a p53-independent fashion and may also contribute to radiosensitising potential of dubermatinib [43,44]. Indeed, in acute myeloid leukaemia the use of dubermatinib as an antitumour agent has been proposed even in *TP53* null contexts [45].

Finally, the therapeutic potential of this new combination was established in a radioresistant HCT 116 model, in 3D cultures and in colorectal PDTO rather than in animal models; however, several considerations mitigate this limitation. First, the effect is reproduced across three systems of increasing complexity and segregates with TP53 status in all of them. Second, the mechanism described here is cell-intrinsic, as radiosensitisation relies mainly on AURKB inhibition rather than on microenvironmental cues, which are therefore unlikely to alter target engagement. Third, patient-derived organoids retain the molecular features of the originating tumour, and in rectal and colorectal cancer PDTO responses to chemoradiation have shown concordance with clinical responses [46]; these models have also been successfully used to identify pharmacological radiosensitisation strategies [47]. In our study, preservation of the native TP53 status allowed the proposed biomarker to be interrogated in a genetically faithful context. Finally, the information that an in vivo study would provide on drug exposure and systemic tolerability is already available in humans: the pharmacological profile of dubermatinib has been evaluated in clinical trials (e.g. NCT02729298, NCT04518345), demonstrating an acceptable safety profile and oral bioavailability as a single agent [48], advantages that could distinguish it from other AURKB inhibitors such as barasertib [49,50]. We acknowledge, however, that PDTO do not recapitulate determinants of radioresponse such as tumour oxygenation or normal tissue tolerance. Future work should therefore evaluate this combination in vivo using fractionated irradiation schedules in p53 WT and p53-null tumours, together with normal tissue endpoints, in order to fully define its therapeutic window. Beyond the mechanism described here, other activities of dubermatinib may also contribute to its radiosensitising potential. Among these, the induction of ROS reported in neuroblastoma cells [51] could act in concert with the role of p53 in the cellular redox response [52,53], representing a complementary route worth exploring.

In summary, dubermatinib radiosensitises tumour cells through inhibition of AURKB and independently of AXL, in a manner that requires functional p53 (Fig. 8C). This was consistent across 2D and 3D cultures, radioresistant cells and, most importantly, patient-derived organoids with defined *TP53* status. Our findings identify *TP53* as a candidate predictive biomarker for this combination and support the clinical evaluation of dubermatinib as a radiosensitiser in p53-proficient tumours.

## Data Availability Statement

All data and materials are available upon reasonable request. RNA-seq analysis data for expression have been deposited in the Gene Expression Omnibus (GEO) under the accession code GSE289613.

## CRediT authorship contribution statement

Cristina Garnés-García: Conceptualization, Methodology, Investigation, Formal analysis, Visualization, Writing – review & editing. Pablo Fernández-Aroca: Investigation, Formal analysis, Visualization, Writing – review & editing. Diego M. Fernández-Aroca: Formal analysis, Visualization, Writing – review & editing. José Antonio Encinar: Software, Formal analysis, Writing – review & editing. Natalia García-Flores: Investigation, Writing – review & editing. Sebastia Sabater: Resources, Writing – review & editing. Ignacio Andrés: Resources, Writing – review & editing. Rafael Colmenares-Fernández: Resources, Writing – review & editing. Juan Trujillo-García: Resources, Writing – review & editing. Jaime Jiménez-Suárez: Investigation, Writing – review & editing. Borja Belandia: Investigation, Writing – review & editing. Francisco J. Cimas: Investigation, Writing – review & editing. Nils Cordes: Conceptualization, Supervision, Methodology, Writing – review & editing. Guillermo de Cárcer: Methodology, Writing – review & editing. María José Ruiz-Hidalgo: Investigation, Writing – review & editing. Antonio Barbáchano: Investigation, Formal analysis, Resources, Visualization, Writing – review & editing. Asunción Fernández-Barral: Investigation, Formal analysis, Resources, Visualization, Writing – review & editing.. Ricardo Sánchez-Prieto: Conceptualization, Supervision, Writing – original draft, Writing – review & editing, Funding acquisition, Project administration.

## Declaration of generative AI and AI-assisted technologies in the manuscript preparation process

During the preparation of this work the authors used ChatGPT and CLAUDE in order to review the spelling and grammar of the manuscript. After using this tool/service, the authors reviewed and edited the content as needed and take full responsibility for the content of the published article.

---

**Supplementary Fig. 1. Single-agent effect of dubermatinib on cell viability in the cell lines used** Cells were plated in a 48 well (5 · 10^3^cells/well) 24 h prior to treatment with vehicle (DMSO) or dubermatinib (10 nM) during 24 h. Cell viability was assessed by MTT assay in three independent experiments, each performed in triplicate.

**Supplementary Fig. 2. Dubermatinib effect in the lung cell lines A549 and H1299**. Clonogenic assays for A549 (A) and H1299 (B) cells performed as described in Figure 1A–B. Cells were pretreated with vehicle (DMSO) or dubermatinib (10 nM) for 24 h before IR with the indicated doses of X-rays. The two-way ANOVA followed by Bonferroni´s multiple comparison test was used to assess statistical significance. (C) Left panel: representative dot plots of apoptosis induction 48 h after irradiation (4 Gy) in A549 cells pretreated with vehicle (DMSO) or dubermatinib (10 nM) during 24h prior to IR. Right panel: Quantification of the percentage of apoptotic cells from three independent experiments. (D) Same as in (C) for H1299 cells. Error bars mean SD. The unpaired Student’s t-test was used to assess the statistical significance. The statistical significance of differences is as follows: \*\**p* < 0.01 and \*\*\**p* < 0.001.

**Supplementary Fig. 3**. **Dubermatinib does not modulate ATM signalling pathway or DNA repair in response to ionising radiation**. (A) HCT 116 cells were plated onto cell culture slides and 24 h later exposed to vehicle (DMSO) or dubermatinib (10 nM) for additional 24 h. Following X-ray IR (10 Gy), cells were fixed and processed for immunocytochemistry against phospho-Histone H2AX (γ-H2AX, Ser139). Left panel: Representative fluorescence microscopy images (green: γ-H2AX, blue: DAPI nuclear counterstain; scale bar = 25 µm). Right panel: Violin plot showing the quantification of average γ-H2AX foci number per nuclei from three independent experiments. Statistical significance was evaluated by one-way ANOVA followed by Bonferroni’s multiple comparison test. (B) KAP1 phosphorylation was evaluated in HCT 116 cells in presence (+) or absence (-) of dubermatinib (10 nM, 24 h pretreatment) by Western blot at the indicated time points post-IR (10 Gy). Cells were treated with vehicle (DMSO) or dubermatinib (10 nM) for 24 h before IR. Total KAP1 and Tubulin served as loading controls. Blots from a representative experiment out of three with similar results are shown. (C) Alkaline comet assay analysis in HCT 116 cells pretreated with vehicle (DMSO) or dubermatinib (10 nM, 24 h) and exposed to X-rays (6 Gy). DNA damage was evaluated at the indicated time points post-IR. Left panel: Representative image of one cell per condition, shown at higher magnification (scale bar represents 10 µm). A minimum of 100 cells per condition were analysed across two independent experiments. Right panel: Bar graph quantification of relative comet tail moment. Statistical significance was evaluated by one-way ANOVA followed by Bonferroni’s multiple comparison test. Error bars denote standard deviation (SD).

**Supplementary Fig. 4. Effect of CDK7 interference on dubermatinib-associated radiosensitivity in HCT 116 cells.** (A) CDK7 expression levels were evaluated in HCT 116 cells infected with lentiviruses carrying empty vector (E.V.) or shRNA targeting CDK7 (sh-CDK7-1 and sh-CDK7-2) by RT-qPCR (left panel, average of three independent experiments) using GAPDH as an endogenous control and by Western blot (right panel) using Vinculin as a loading control. Statistical significance was evaluated by one-way ANOVA followed by Bonferroni’s multiple comparison test. (B) HCT 116 cells infected with lentiviruses carrying E.V., sh-CDK7-1, or sh-CDK7-2 were plated and 24 h later exposed to vehicle (DMSO) or dubermatinib (10 nM) for an additional 24 h. Cells were then irradiated with the indicated doses of X-rays, and cell survival was evaluated by clonogenic assay. Surviving fractions were normalised to respective unirradiated controls, and survival curves were fitted using the linear-quadratic model. Bottom tables show the calculated surviving fraction at 2 Gy (SF2Gy ± SD). Statistical significance was assessed by two-way ANOVA followed by Bonferroni’s multiple comparison test. Error bars denote standard deviation (SD). Statistical significance is indicated as follows: * *p* < 0.05, *** *p* < 0.001.

**Supplementary Fig. 5**. **Evaluation of Merlin and Histone H3 phosphorylation in response to dubermatinib in the A549 cell line**. A549 cells were treated with dubermatinib (10 nM), and protein extracts were collected at the indicated time points (0, 15, 30, and 60 min). Phosphorylation levels of Merlin (p-Merlin) and Histone H3 (p-H3), along with total Merlin and Histone H3 (H3), were analysed by Western blot. GAPDH was used as a loading control. Representative blots from two independent experiments with similar results are shown.

**Supplementary Fig. 6. Effect of Aurora Kinase B interference on cell proliferation and apoptosis in HCT 116 cell line.** (A) AURKB expression was evaluated in HCT 116 cells infected with lentiviruses carrying empty vector (E.V.) or shRNA targeting AURKB (sh-AURKB) by RT-qPCR (left panel, average of three independent experiments) and by Western blot (right panel) using GAPDH as a loading control. Statistical significance was evaluated by unpaired Student’s t-test. (B) Cumulative cell number assay in HCT 116 cells carrying E.V. or sh-AURKB. Data represent the average of three independent infection pools. Statistical significance was assessed by two-way ANOVA followed by Bonferroni’s multiple comparison test. (C) Left panel: Representative flow cytometry dot plots (Annexin V/Propidium Iodide staining) of apoptosis 72 h post-selection with puromycin in HCT 116 cells carrying E.V. or sh-AURKB. Right panel: Quantification dot plot of the percentage of apoptotic cells from independent infection pools. Error bars denote standard deviation (SD). Statistical significance was assessed by unpaired Student’s t-test. Statistical significance is indicated as follows: ** p < 0.01, *** p < 0.001.

**Supplementary Fig. 7. Selective Aurora kinase B inhibition by barasertib recapitulates dubermatinib-mediated cell cycle arrest and the radiosensitising effect.** (A) Left panel: Representative DNA content profiles analysed by flow cytometry in HCT 116 cells treated with vehicle (DMSO), dubermatinib (10 nM), or barasertib (10 nM) for 24 h. Right panel: Stacked bar graph showing the percentage of cell population in each phase of the cell cycle from three independent experiments. Statistical significance was assessed by two-way ANOVA followed by Bonferroni’s multiple comparison test. (B) Phosphorylation levels of Histone H3 (p-H3) and total Histone H3 (H3) were evaluated in HCT 116 cells by Western blot at the indicated time points (1 h and 24 h) following treatment with vehicle (DMSO), dubermatinib (10 nM), or barasertib (10 nM). Total H3 served as a loading control. Representative blots from three independent experiments with similar results are shown. (C) Upper panel: Clonogenic survival assay for HCT 116 cells. Cells were plated and 24 h later exposed to vehicle (DMSO), dubermatinib (10 nM), or barasertib (50 nM) for an additional 24 h. Cells were then irradiated with the indicated doses of X-rays, and media was immediately replaced. Surviving fractions were normalised to respective unirradiated controls, and survival curves were fitted using linear-quadratic model. Lower panel: Surviving fraction at 2 Gy (SF2Gy) ± SD. Error bars denote standard deviation (SD). Statistical significance is indicated as follows: * *p* < 0.05, ** *p* < 0.01, *** *p* < 0.001.

**Supplementary Fig. 8. Selective Aurora Kinase B inhibition by barasertib recapitulates dubermatinib-mediated mitotic arrest and radiosensitisation in A549 cells**. (A) Stacked bar graph showing the percentage of cell population in each phase of the cell cycle in A549 cells treated with vehicle (DMSO), dubermatinib (10 nM), or barasertib (25 nM) for 24 h. Data represent the mean of three independent experiments. Statistical significance was assessed by two-way ANOVA followed by Bonferroni’s multiple comparison test. (B) Phosphorylation levels of Histone H3 (p-H3) and total Histone H3 (H3) were evaluated in A549 cells by Western blot 1 h post-treatment with vehicle (DMSO), dubermatinib (10 nM), or barasertib (10 nM). GAPDH served as a loading control. Blots from a representative experiment out of three with similar results are shown. (C) Upper panel: Clonogenic assay for A549 cells pretreated with vehicle (DMSO), dubermatinib (10 nM), or barasertib (50 nM) for 24 h prior to X-ray irradiation. Surviving fractions were normalised to respective unirradiated controls, and survival curves were fitted using linear-quadratic model. Lower panel: Surviving fraction at 2 Gy (SF2Gy) ± SD. Error bars denote standard deviation (SD). Statistical significance was assessed by two-way ANOVA followed by Bonferroni’s multiple comparison test. Statistical significance is indicated as follows: *** *p* < 0.001.

**Supplementary Fig. 9. p53 status determines the transcriptional response to dubermatinib in the isogenic HCT 116 model. HCT 116 p53+/+ (p53_WT) and p53−/− (p53_Null).** Cells were treated with vehicle (DMSO) or 10 nM dubermatinib for 24 h and gene expression was profiled by RNA-seq. (A) Principal component analysis (PCA) of gene expression profiles along PC1 (61.55% of variation) and PC2 (26.05% of variation). Colour indicates p53 status (green: WT; cyan: Null) and symbol shape indicates treatment (circle: control; triangle: dubermatinib). (B) Volcano plots of differential gene expression between dubermatinib- and vehicle-treated p53+/+ (left) and p53−/− (right) cells. Genes are represented as dots and the colour indicates the effect of dubermatinib: red, upregulated genes (n = 490 in p53+/+; n = 226 in p53−/−); blue, downregulated genes (n = 358 in p53+/+; n = 194 in p53−/−); black, non-differentially expressed genes (Non-DE). Differentially expressed genes were defined as those showing adjusted p-value < 0.05 and |log2 fold change| > 0.5. (C) Dot plots of KEGG pathways significantly over-represented among genes up- or downregulated by dubermatinib in p53+/+ (upper panel) and p53−/− (lower panel) cells; the 10 most significant pathways per direction are shown. (D) Venn diagram showing the overlap of KEGG pathways significantly enriched among dubermatinib-regulated genes in p53+/+ and p53−/− cells. Boxes show pathways specific to p53+/+ cells (WT-only), p53−/− cells (Null-only) or common to both genotypes (Common).

**Supplementary Fig. 10. Effect of dubermatinib on p53 protein and transcript levels compared to proteasome inhibition**. (A) Ubiquitin and p53 expression were evaluated in HCT 116 cells in the presence (+) or absence (-) of dubermatinib (50 nM) and MG132 (10 µM) during 4h by Western blot using GAPDH as a loading control. B) *TP53* mRNA expression was analysed in HCT 116 cells in the presence (+) or absence (-) of dubermatinib (50 nM) and MG132 (10 µM) during 4 h by RT-qPCR using GAPDH as an endogenous control. The one-way ANOVA test followed by Bonferroni´s multiple comparison test was used to assess statistical significance.

Supplementary Fig. 11. Effect of dubermatinib 10 nM and 4 Gy on patient-derived colorectal cancer organoids relative to untreated controls. *TP53* WT (#30 and #66) and *TP53*-mutant (#53 and #57) PDTO were treated with vehicle (DMSO) or dubermatinib (10 nM) for 24 h and subsequently exposed to 0 or 4 Gy. Cell viability was measured 96 h after irradiation. All conditions were normalised to the corresponding vehicle-treated, non-irradiated control (0 Gy). Data represent the mean ± SD of three technical replicates.

## Abbreviations

3D: three-dimensional
AURKA: Aurora kinase A
AURKB: Aurora kinase B
GSEA: Gene Set Enrichment Analysis
IR: ionising radiation
ORA: over-representation analysis
PDTO: patient-derived tumour organoid
SD: standard deviation
SF: surviving fraction
shRNA: short hairpin RNA
WT: wild type

