## Supplementary Figures 1-11 for "Dubermatinib radiosensitises tumour models through AXL-independent AURKB inhibition in a p53-dependent manner"

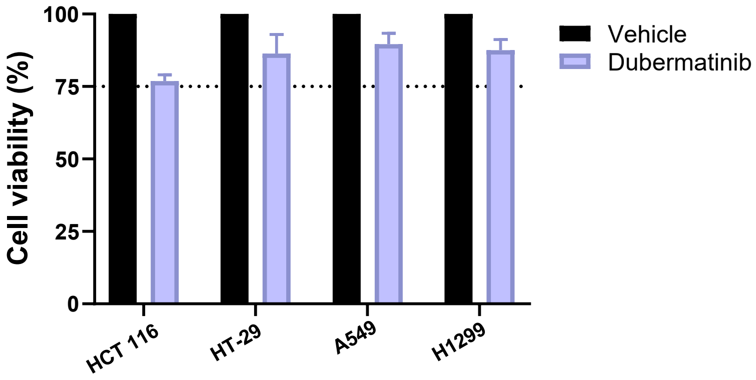


**Supplementary Fig. 1. Single-agent effect of dubermatinib on cell viability in the cell lines used.** Cells were plated in a 48 well plate ($5 \cdot 10^3$cells/well) 24 h prior to treatment with vehicle (DMSO) or dubermatinib (10 nM) during 24 h. Cell viability was assessed by MTT assay in three independent experiments, each performed in triplicate.

Supp.2

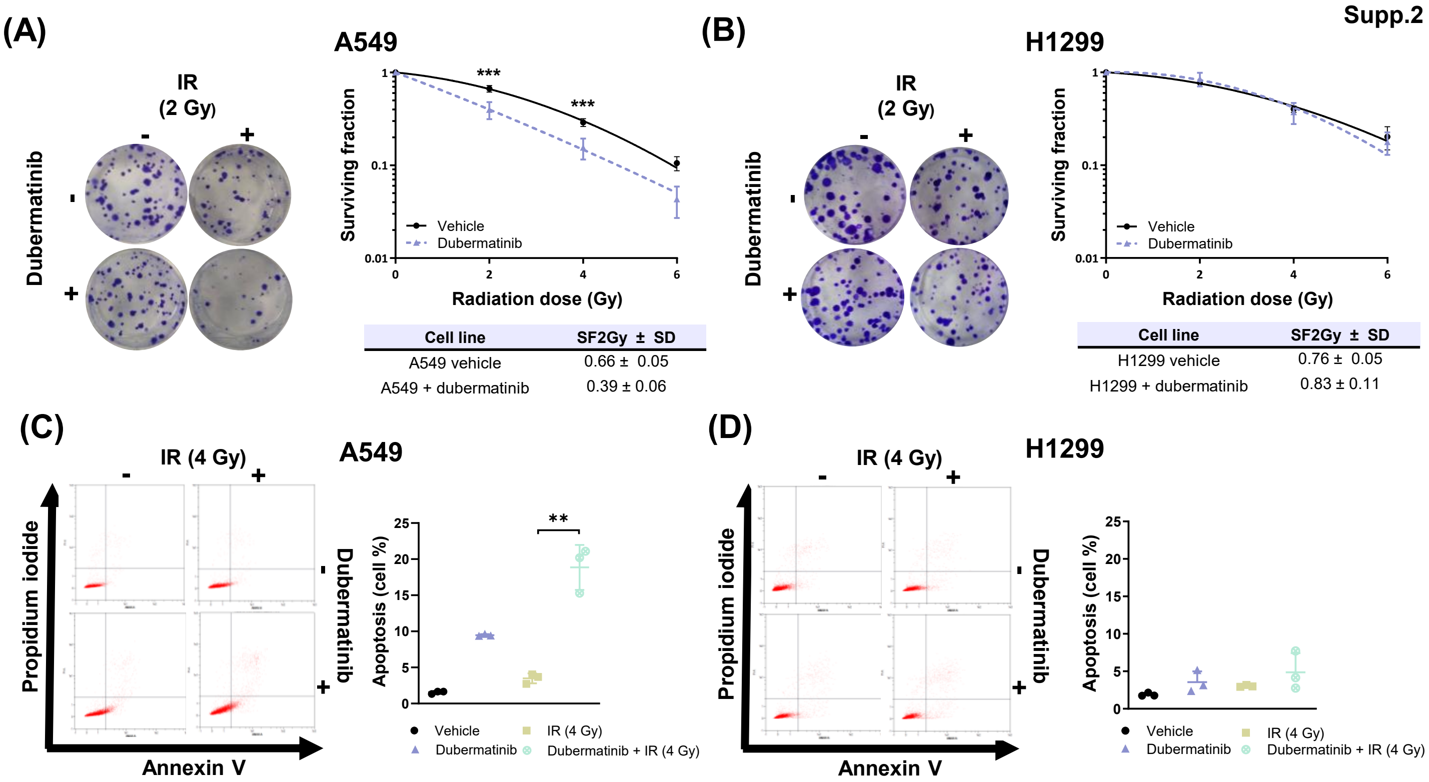


| Cell line | SF2Gy ± SD |
| --- | --- |
| A549 vehicle | 0.66 ± 0.05 |
| A549 + dubermatinib | 0.39 ± 0.06 |

| Cell line | SF2Gy ± SD |
| --- | --- |
| H1299 vehicle | 0.76 ± 0.05 |
| H1299 + dubermatinib | 0.83 ± 0.11 |

**Supplementary Fig. 2. Dubermatinib effect in the lung cell lines A549 and H1299**. Clonogenic assays for A549 (A) and H1299 (B) cells performed as described in Figure 1A–B. Cells were pretreated with vehicle (DMSO) or dubermatinib (10 nM) for 24 h before IR with the indicated doses of X-rays. The two-way ANOVA followed by Bonferroni´s multiple comparison test was used to assess statistical significance. (C) Left panel: representative dot plots of apoptosis induction 48 h after irradiation (4 Gy) in A549 cells pretreated with vehicle (DMSO) or dubermatinib (10 nM) during 24h prior to IR. Right panel: Quantification of the percentage of apoptotic cells from three independent experiments. (D) Same as in (C) for H1299 cells. Error bars mean SD. The unpaired Student´s t-test was used to assess the statistical significance. The statistical significance of differences is as follows: **$p < 0.01$ and ***$p < 0.001$.

**(A)** **HCT 116**

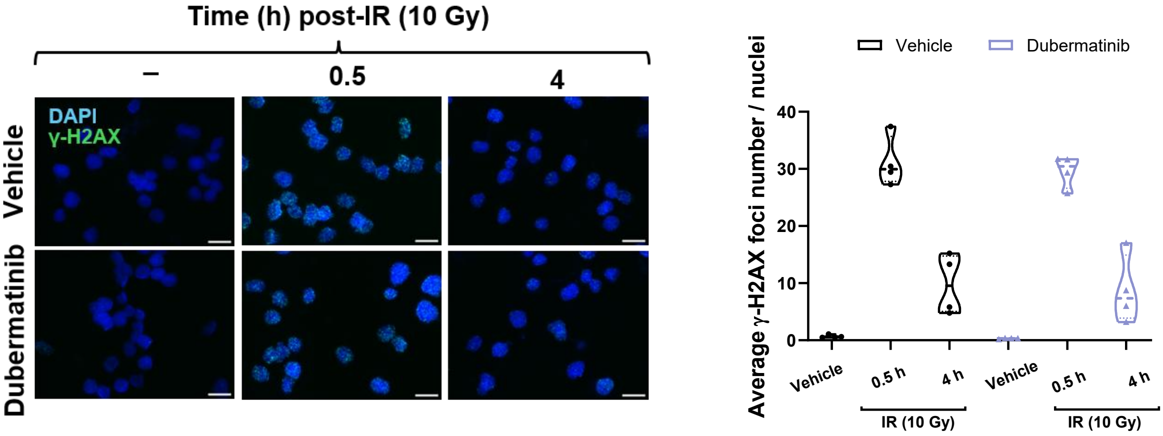


**(B)** **HCT 116**

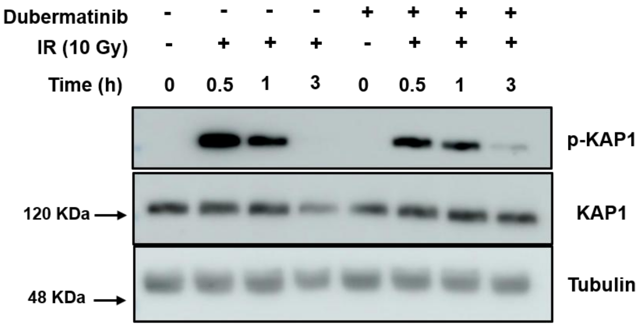


**(C)** **HCT 116**

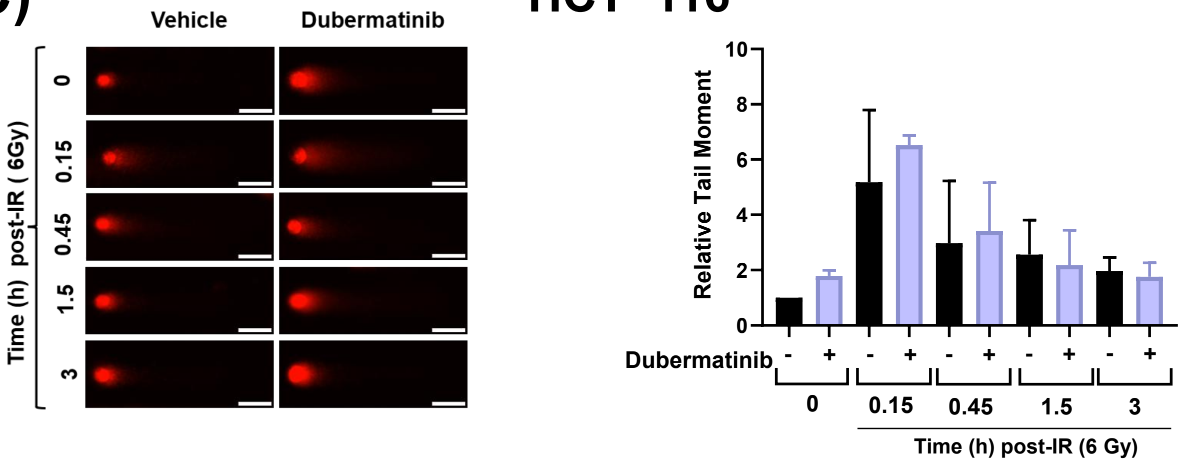


**Supplementary Fig. 3**. **Dubermatinib does not modulate ATM signalling pathway or DNA repair in response to ionising radiation**. (A) HCT 116 cells were plated onto cell culture slides and 24 h later exposed to vehicle (DMSO) or dubermatinib (10 nM) for additional 24 h. Following X-ray IR (10 Gy), cells were fixed and processed for immunocytochemistry against phospho-Histone H2AX (γ-H2AX, Ser139). Left panel: Representative fluorescence microscopy images (green: γ-H2AX, blue: DAPI nuclear counterstain; scale bar = 25 µm). Right panel: Violin plot showing the quantification of average γ-H2AX foci number per nuclei from three independent experiments. Statistical significance was evaluated by one-way ANOVA followed by Bonferroni's multiple comparison test. (B) KAP1 phosphorylation was evaluated in HCT 116 cells in presence (+) or absence (-) of dubermatinib (10 nM, 24 h pretreatment) by Western blot at the indicated time points post-IR (10 Gy). Cells were treated with vehicle (DMSO) or dubermatinib (10 nM) for 24 h before IR. Total KAP1 and Tubulin served as loading controls. Blots from a representative experiment out of three with similar results are shown. (C) Alkaline comet assay analysis in HCT 116 cells pretreated with vehicle (DMSO) or dubermatinib (10 nM, 24 h) and exposed to X-rays (6 Gy). DNA damage was evaluated at the indicated time points post-IR. Left panel: Representative image of one cell per condition, shown at higher magnification (scale bar represents 10 µm). A minimum of 100 cells per condition were analysed across two independent experiments. Right panel: Bar graph quantification of relative comet tail moment. Statistical significance was evaluated by one-way ANOVA followed by Bonferroni's multiple comparison test. Error bars denote standard deviation (SD).

**(A)**

**HCT 116**

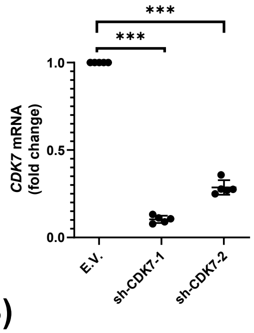


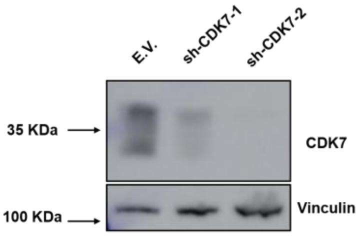


**(B)**

**HCT 116**

**E.V.**

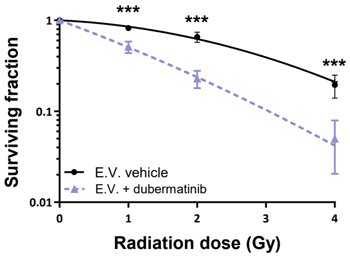


| Cell line | SF2Gy ± SD |
| --- | --- |
| E.V. vehicle | 0.62 ± 0.06 |
| E.V. + dubermatinib | 0.24 ± 0.05 |

**sh-CDK7-1**

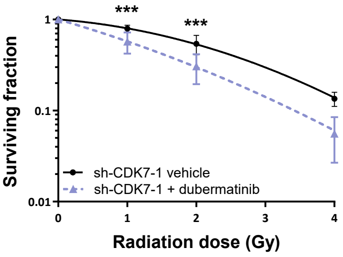


| Cell line | SF2Gy ± SD |
| --- | --- |
| sh-CDK7-1 vehicle | 0.55 ± 0.15 |
| sh-CDK7-1 + dubermatinib | 0.30 ± 0.12 |

**sh-CDK7-2**

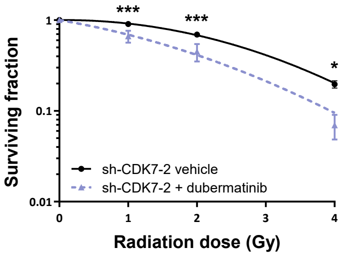


| Cell line | SF2Gy ± SD |
| --- | --- |
| sh-CDK7-2 vehicle | 0.68 ± 0.02 |
| sh-CDK7-2 + dubermatinib | 0.41 ± 0.05 |

**Supplementary Fig. 4. Effect of CDK7 interference on dubermatinib-associated radiosensitivity in HCT 116 cells.** (A) CDK7 expression levels were evaluated in HCT 116 cells infected with lentiviruses carrying empty vector (E.V.) or shRNA targeting CDK7 (sh-CDK7-1 and sh-CDK7-2) by RT-qPCR (left panel, average of three independent experiments) using GAPDH as an endogenous control and by Western blot (right panel) using Vinculin as a loading control. Statistical significance was evaluated by one-way ANOVA followed by Bonferroni's multiple comparison test. (B) HCT 116 cells infected with lentiviruses carrying E.V., sh-CDK7-1, or sh-CDK7-2 were plated and 24 h later exposed to vehicle (DMSO) or dubermatinib (10 nM) for an additional 24 h. Cells were then irradiated with the indicated doses of X-rays, and cell survival was evaluated by clonogenic assay. Surviving fractions were normalised to respective unirradiated controls, and survival curves were fitted using the linear-quadratic model. Bottom tables show the calculated surviving fraction at 2 Gy (SF2Gy ± SD). Statistical significance was assessed by two-way ANOVA followed by Bonferroni's multiple comparison test. Error bars denote standard deviation (SD). Statistical significance is indicated as follows: * $p < 0.05$, *** $p < 0.001$.

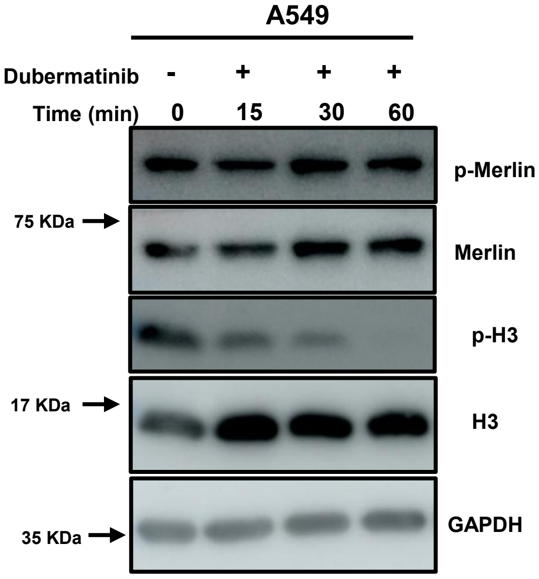



**Supplementary Fig. 5**. **Evaluation of Merlin and Histone H3 phosphorylation in response to dubermatinib in the A549 cell line**. A549 cells were treated with dubermatinib (10 nM), and protein extracts were collected at the indicated time points (0, 15, 30, and 60 min). Phosphorylation levels of Merlin (p-Merlin) and Histone H3 (p-H3), along with total Merlin and Histone H3 (H3), were analysed by Western blot. GAPDH was used as a loading control. Representative blots from two independent experiments with similar results are shown.

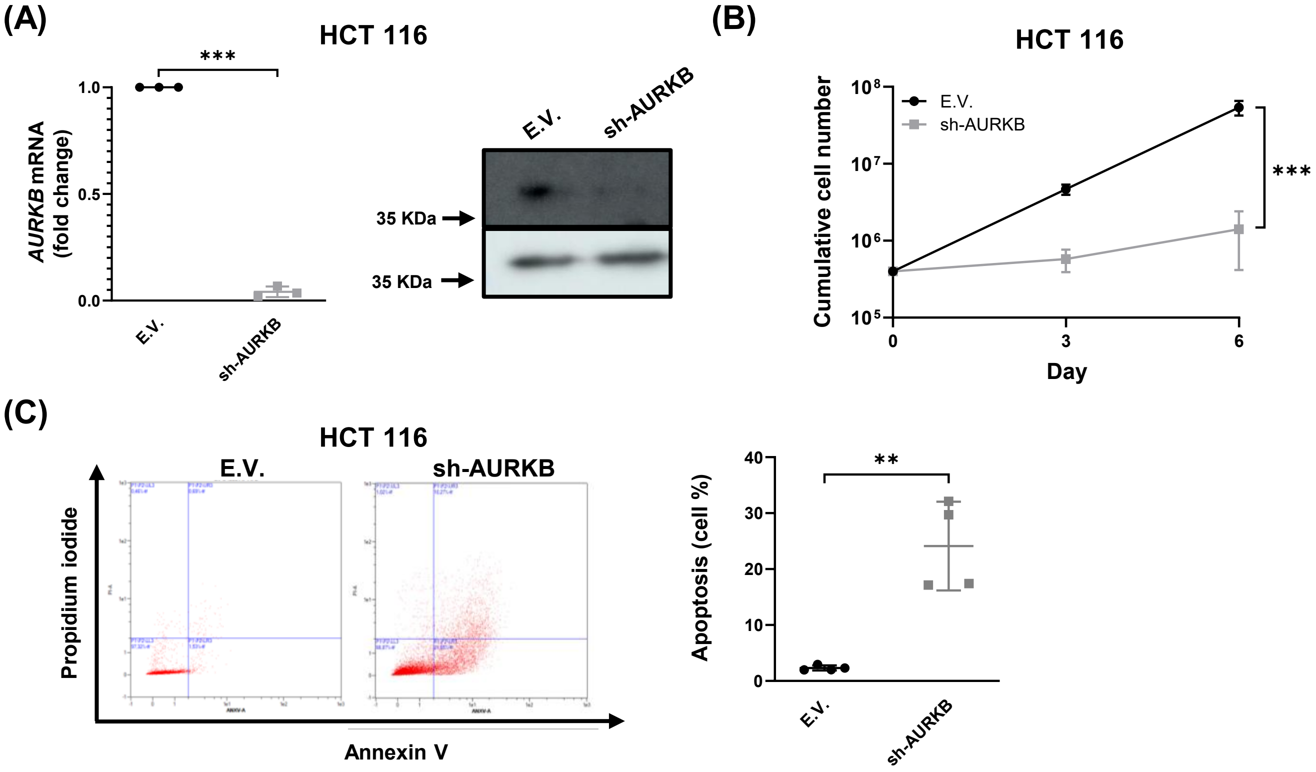


**Supplementary Fig. 6. Effect of Aurora Kinase B interference on cell proliferation and apoptosis in HCT 116 cell line.** (A) AURKB expression was evaluated in HCT 116 cells infected with lentiviruses carrying empty vector (E.V.) or shRNA targeting AURKB (sh-AURKB) by RT-qPCR (left panel, average of three independent experiments) and by Western blot (right panel) using GAPDH as a loading control. Statistical significance was evaluated by unpaired Student's t-test. (B) Cumulative cell number assay in HCT 116 cells carrying E.V. or sh-AURKB. Data represent the average of three independent infection pools. Statistical significance was assessed by two-way ANOVA followed by Bonferroni's multiple comparison test. (C) Left panel: Representative flow cytometry dot plots (Annexin V/Propidium Iodide staining) of apoptosis 72 h post-selection with puromycin in HCT 116 cells carrying E.V. or sh-AURKB. Right panel: Quantification dot plot of the percentage of apoptotic cells from independent infection pools. Error bars denote standard deviation (SD). Statistical significance was assessed by unpaired Student's t-test. Statistical significance is indicated as follows: ** $p < 0.01$, *** $p < 0.001$.

(A)

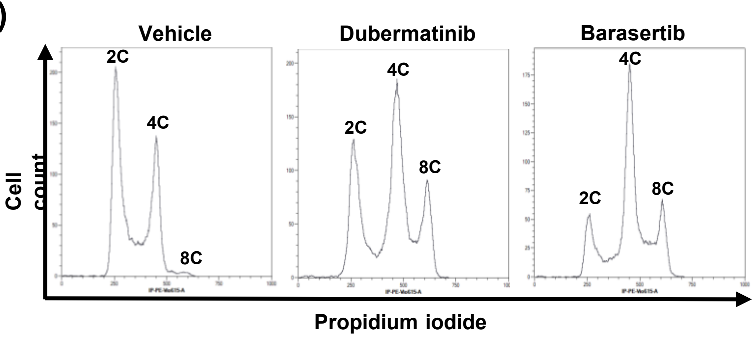


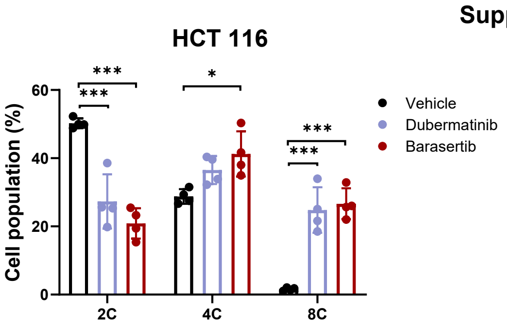


(B)

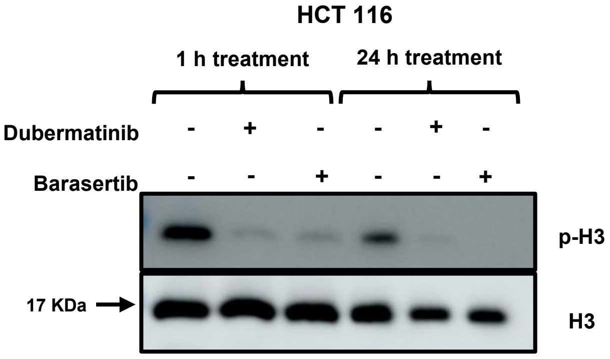


(C)

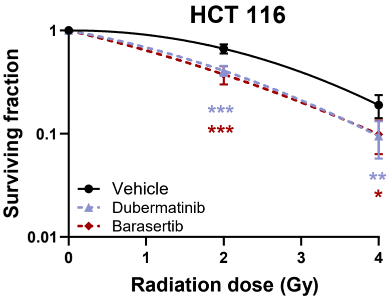


| Cell line | SF2Gy ± SD |
| --- | --- |
| HCT 116 vehicle | 0.67 ± 0.07 |
| HCT 116 + dubermatinib | 0.41 ± 0.05 |
| HCT 116 + barasertib | 0.38 ± 0.07 |

**Supplementary Fig. 7. Selective Aurora kinase B inhibition by barasertib recapitulates dubermatinib-mediated cell cycle arrest and the radiosensitising effect.** (A) Left panel: Representative DNA content profiles analysed by flow cytometry in HCT 116 cells treated with vehicle (DMSO), dubermatinib (10 nM), or barasertib (10 nM) for 24 h. Right panel: Stacked bar graph showing the peachercentage of cell population in phase of the cell cycle from three independent experiments. Statistical significance was assessed by two-way ANOVA followed by Bonferroni's multiple comparison test. (B) Phosphorylation levels of Histone H3 (p-H3) and total Histone H3 (H3) were evaluated in HCT 116 cells by Western blot at the indicated time points (1 h and 24 h) following treatment with vehicle (DMSO), dubermatinib (10 nM), or barasertib (10 nM). Total H3 served as a loading control. Representative blots from three independent experiments with similar results are shown. (C) Upper panel: Clonogenic survival assay for HCT 116 cells. Cells were plated and 24 h later exposed to vehicle (DMSO), dubermatinib (10 nM), or barasertib (50 nM) for an additional 24 h. Cells were then irradiated with the indicated doses of X-rays, and media was immediately replaced. Surviving fractions were normalised to respective unirradiated controls, and survival curves were fitted using linear-quadratic model. Lower panel: Surviving fraction at 2 Gy (SF2Gy) ± SD. Error bars denote standard deviation (SD). Statistical significance is indicated as follows: * $p < 0.05$, ** $p < 0.01$, *** $p < 0.001$.

(A)

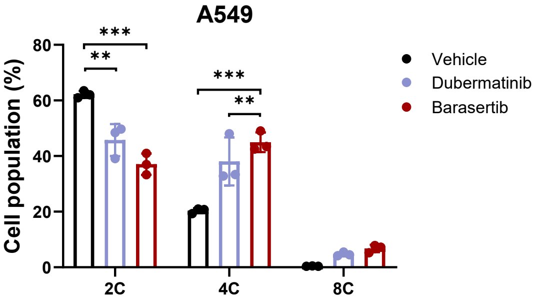


(B)

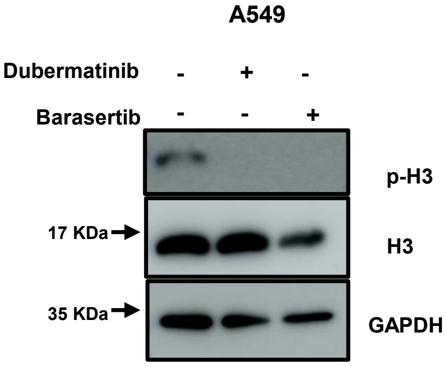


(C)

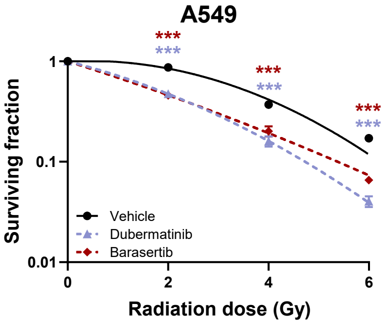


| Cell line | SF2Gy ± SD |
| --- | --- |
| A549 vehicle | 0.85 ± 0.04 |
| A549 + dubermatinib | 0.47 ± 0.02 |
| A549 + barasertib | 0.46 ± 0.02 |

**Supplementary Fig. 8. Selective Aurora Kinase B inhibition by barasertib recapitulates dubermatinib-mediated mitotic arrest and radiosensitisation in A549 cells**. (A) Stacked bar graph showing the percentage of cell population in each phase of the cell cycle in A549 cells treated with vehicle (DMSO), dubermatinib (10 nM), or barasertib (25 nM) for 24 h. Data represent the mean of three independent experiments. Statistical significance was assessed by two-way ANOVA followed by Bonferroni's multiple comparison test. (B) Phosphorylation levels of Histone H3 (p-H3) and total Histone H3 (H3) were evaluated in A549 cells by Western blot 1 h post-treatment with vehicle (DMSO), dubermatinib (10 nM), or barasertib (10 nM). GAPDH served as a loading control. Blots from a representative experiment out of three with similar results are shown. (C) Upper panel: Clonogenic assay for A549 cells pretreated with vehicle (DMSO), dubermatinib (10 nM), or barasertib (50 nM) for 24 h prior to X-ray irradiation. Surviving fractions were normalised to respective unirradiated controls, and survival curves were fitted using linear-quadratic model. Lower panel: Surviving fraction at 2 Gy (SF2Gy) ± SD. Error bars denote standard deviation (SD). Statistical significance was assessed by two-way ANOVA followed by Bonferroni's multiple comparison test. Statistical significance is indicated as follows: *** $p < 0.001$.

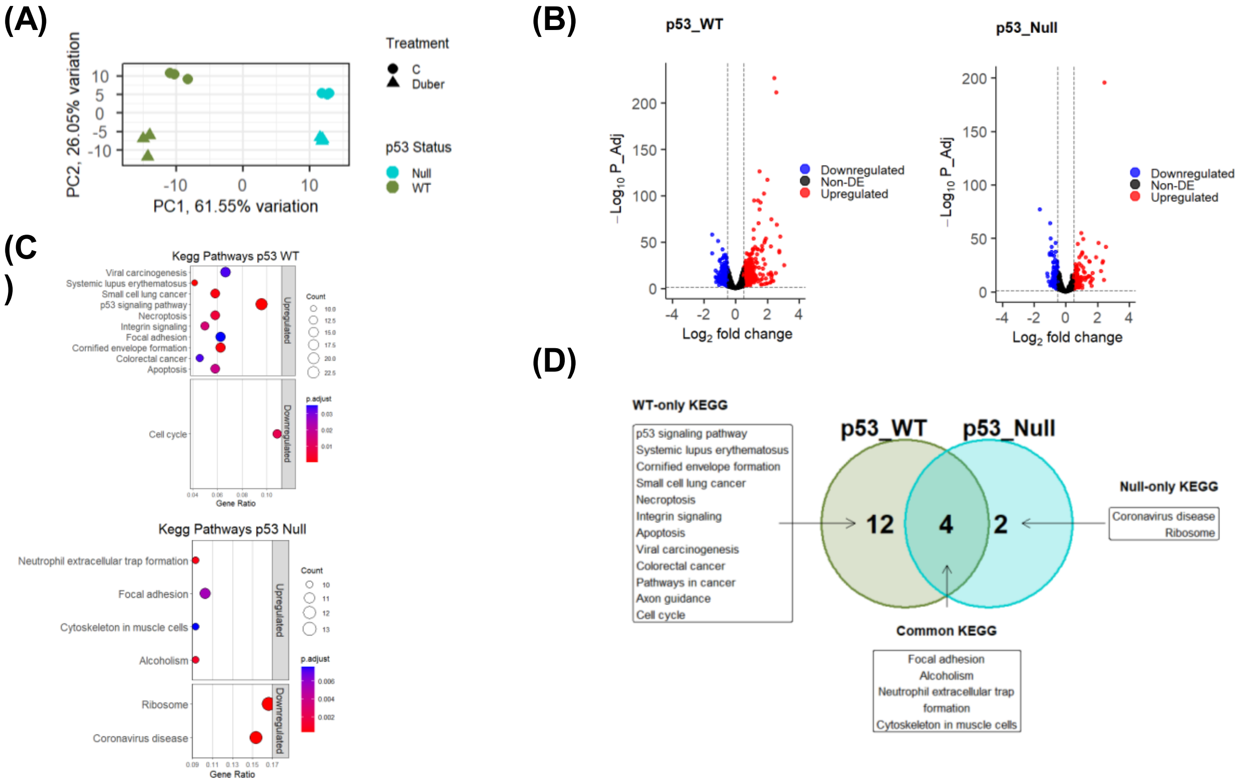


**Supplementary Fig. 9. p53 status determines the transcriptional response to dubermatinib in the isogenic HCT 116 model. HCT 116 p53+/+ (p53_WT) and p53−/− (p53_Null).** Cells were treated with vehicle (DMSO) or 10 nM dubermatinib for 24 h and gene expression was profiled by RNA-seq. (A) Principal component analysis (PCA) of gene expression profiles along PC1 (61.55% of variation) and PC2 (26.05% of variation). Colour indicates p53 status (green: WT; cyan: Null) and symbol shape indicates treatment (circle: control; triangle: dubermatinib). (B) Volcano plots of differential gene expression between dubermatinib- and vehicle-treated p53+/+ (left) and p53−/− (right) cells. Genes are represented as dots and the colour indicates the effect of dubermatinib: red, upregulated genes ($n = 490$ in p53+/+; $n = 226$ in p53−/−); blue, downregulated genes ($n = 358$ in p53+/+; $n = 194$ in p53−/−); black, non-differentially expressed genes (Non-DE). Differentially expressed genes were defined as those showing adjusted p-value $< 0.05$ and |log2 fold change| $> 0.5$. (C) Dot plots of KEGG pathways significantly over-represented among genes up- or downregulated by dubermatinib in p53+/+ (upper panel) and p53−/− (lower panel) cells; the 10 most significant pathways per direction are shown. (D) Venn diagram showing the overlap of KEGG pathways significantly enriched among dubermatinib-regulated genes in p53+/+ and p53−/− cells. Boxes show pathways specific to p53+/+ cells (WT-only), p53−/− cells (Null-only) or common to both genotypes (Common).

**(A)**

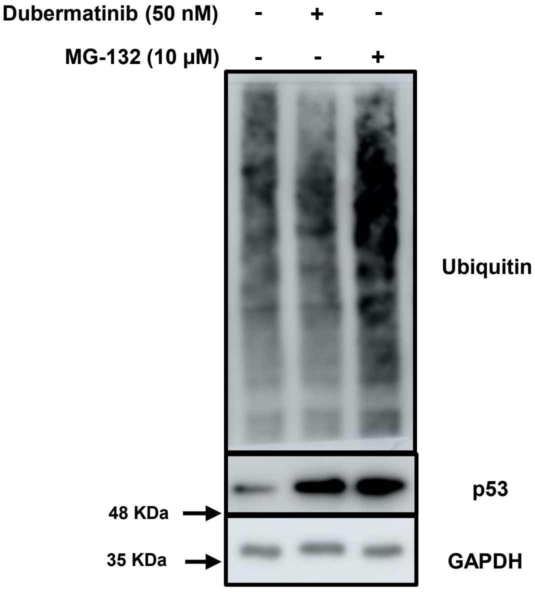


**(B)**

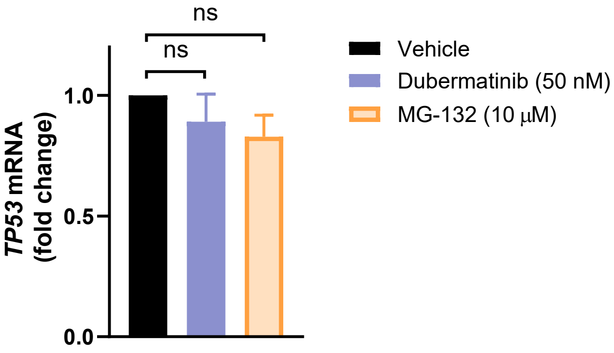


**Supplementary Fig. 10. Effect of dubermatinib on p53 protein and transcript levels compared to proteasome inhibition**. (A) Ubiquitin and p53 expression were evaluated in HCT 116 cells in the presence (+) or absence (-) of dubermatinib (50 nM) and MG132 (10 µM) during 4h by Western blot using GAPDH as a loading control. B) *TP53* mRNA expression was analysed in HCT 116 cells in the presence (+) or absence (-) of dubermatinib (50 nM) and MG132 (10 µM) during 4 h by RT-qPCR using GAPDH as an endogenous control. The one-way ANOVA test followed by Bonferroni´s multiple comparison test was used to assess statistical significance.

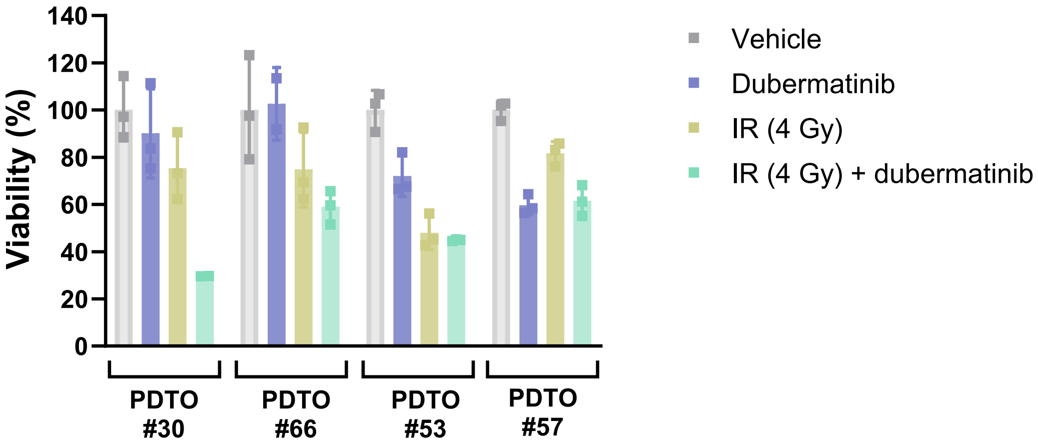



**Supplementary Fig. 11. Effect of dubermatinib 10 nM and 4 Gy on patient-derived colorectal cancer organoids relative to untreated controls.** *TP53* WTWT (#30 and #66) and *TP53*-mutant (#53 and #57) PDTO were treated with vehicle (DMSO) or dubermatinib (10 nM) for 24 h and subsequently exposed to 0 or 4 Gy. Cell viability was measured 96 h after irradiation. All conditions were normalised to the corresponding vehicle-treated, non-irradiated control (0 Gy). Data represent the mean ± SD of three technical replicates.
