## Supplementary material for "Dubermatinib radiosensitises tumour models through AXL-independent AURKB inhibition in a p53-dependent manner": Supplemnentary table

### Supplementary Table 1. Clinical and molecular characteristics of the colorectal cancer patient-derived organoids used in this study

| PDTO | Sex | Age (years) | Tumour location | Stage/TNM | Histology | MMR IHC | *TP53* status | *TP53* alteration | Selected additional somatic alterations |
| --- | --- | --- | --- | --- | --- | --- | --- | --- | --- |
| #30 | Male | 81 | Left colon, splenic flexure | III; pT4aN1bMx | Mucinous adenocarcinoma, moderately differentiated (G2) | Retained | WT | — | ***APC*** p.Pro1457fs; ***KRAS*** p.Gly12Cys; ***TGFBR2*** p.Arg520* |
| #53 | Male | 81 | Left colon | II; pT3N0 | Adenocarcinoma, moderately differentiated (G2) | Retained | Mutant | p.Gly245Asp | ***APC*** p.Arg216*; ***KRAS*** p.Gly12Asp; ***SOX9*** p.Glu220* |
| #57 | Male | 86 | Sigmoid colon | III; pT4aN1b | Colorectal adenocarcinoma, moderately differentiated | Retained | Mutant | p.Arg337Cys | ***APC*** p.Leu292fs |
| #66 | Male | 76 | Sigmoid colon | II; pT3N0Mx | Adenocarcinoma, moderately differentiated | Not assessed | WT | — | ***APC*** p.Ser1128*; ***NRAS*** p.Gly12Ser |

*Abbreviations: PDTO, patient-derived tumour organoid; MMR, mismatch repair; IHC, immunohistochemistry; WT, wild type; —, no somatic TP53 alteration detected.*

*Somatic alterations were identified by whole-exome sequencing as described in Supplementary Methods. Only selected cancer-relevant alterations are shown.*
