## Supplementary material for "Dubermatinib radiosensitises tumour models through AXL-independent AURKB inhibition in a p53-dependent manner": Supplemnentary Materials and methods

### Supplementary Information 1

#### 1. Cell lines and Patient-derived colorectal cancer organoids

HCT 116 (RRID: CVCL_0291), HT-29 (RRID: CVCL_0320), A549 (RRID: CVCL_0023), H1299 (RRID: CVCL_0060) and HEK293T (RRID: CVCL_0063) cells have been obtained from ATCC (LGC Standards S.L.U., Barcelona, Spain) and cultured as previously described [1]. HCT 116 p53 +/+ and -/- were provided by B. Vogelstein (Johns Hopkins University School of Medicine, Baltimore, Maryland, USA).

The radioresistant HCT 116 model (RR80) was generated by weekly IR exposure (4 Gy/week for 20 weeks, total dose accumulated 80 Gy) using a 600C linear accelerator (Varian), with medium replacement and recovery between doses. A parental control (RR0) was subcultured in parallel under the same conditions without IR exposure. Cells were maintained in 5 % CO2 and 37° C; and grown in Dulbecco’s modified Eagle’s medium supplemented with 10 % fetal bovine serum, 1 % glutamine and 1 % penicillin/streptomycin. All cell culture reagents were provided by Lonza (Cultek S.L., Madrid, Spain). Cultures were periodically tested for mycoplasma contamination and authenticated by the GenePrint® 10 System (Promega, Madison, WI, USA), and data were analysed using the GENEMAPPER® ID-X v1.2 software (Applied Biosystems, Waltham, MA, USA) at the genomic core facility of the Instituto de Investigaciones Biomédicas Sols-Morreale, Madrid, Spain.

Colorectal tumour samples used for generation of the patient-derived tumour organoid (PDTO) cultures were obtained through the IdiPAZ Biobank (PT23/00028), which is integrated into the Spanish Biobank Network. The collection and experimental use of human samples were approved by the Ethics Committee of Hospital Universitario La Paz under protocols HULP-PI-1425, HULP-PI-3196, HULP-PI-4462 and HULP-PI-6274. All participants provided written informed consent.

PDTOs were generated and maintained following previously published protocols [2]. Briefly, colorectal tumour specimens were mechanically fragmented and enzymatically dissociated with collagenase type IV (1mg/mL, Sigma-Aldrich). Following further mechanical dissociation and filtration, the resulting cells were embedded in Matrigel (Corning) and expanded using tumour-specific organoid culture medium [Advanced DMEM/F12, 10mM HEPES, 10mM Glutamax, (Thermo-Scientific), 1xN2 supplement

(Thermo Fisher Scientific), 1xB27 supplement (Thermo Fisher Scientific), 1 mM N-acetyl-L-cysteine (Sigma-Aldrich), 1:500 Primocin, 0.1 μg/mL Noggin (MedChem), 1 μg/mL Gastrin (Tocris), 50 ng/mL EGF (Peprotech), 0.02 μM PGE2 (Sigma-Aldrich), 1 μM LY-2157299 (Axon-Medchem), and 10 μM SB-202190 (Sigma-Aldrich)]. Cultures were maintained by periodic removal of Matrigel, dissociation of the organoids and re-embedding in fresh Matrigel. Culture medium was replaced every other day.

The mutational status of the PDTO were established by whole-exome sequencing. DNA was isolated from PDTO cultures after removal of Matrigel. Library preparation, exome enrichment, sequencing and primary bioinformatic processing were carried out by Macrogen Inc. (Seoul, South Korea), using the SureSelect V8-Post capture system and paired-end 150-bp sequencing on an Illumina platform. Sequence reads were mapped to the GRCh38 human reference genome, and single-nucleotide variants and short insertions/deletions were identified using an analysis workflow based on GATK Best Practices. Somatic variants were established by comparison with matched normal DNA obtained either from normal colorectal organoids or from non-tumour colorectal tissue from the corresponding patient. PDTO used for the current experiments (see supplementary table 1) were selected on the basis of their *TP53* mutational status.

#### 2. Plasmids, chemicals and antibodies

Plasmids used for short hairpin RNA (shRNA) interference were purchased from Merck (Madrid, Spain) as follows: Human pLKO.1-puro-shRNA-AXL (TRCN0000001039 and TRCN0000001040), pLKO.1-puro-shRNA-CDK7 (TRCN0000000592 and TRCN0000230910), pLKO.1-puro-shRNA-AURKB (TCRN0000000776), pLKO.1-puroshRNA-p53 and Empty Vector (E.V.) have been previously described [1]. Dubermatinib and barasertib (MedChemExpress, EURODIAGNOSTICO S.L., Madrid, Spain), were dissolved in DMSO, aliquoted, and stored at -80° C. Puromycin (Merck) was dissolved in double-distilled water, aliquoted, and stored at -20° C.

Primary antibodies were diluted in TBS-T containing 5% bovine serum albumin (BSA), unless otherwise stated. The following antibodies were used: AXL (1:1000; #8661), AURKB (1:1000; #3094), CDK7 (1:2000; #2090), histone H3 (1:1000; #9715), phospho-histone H3 (Ser10) (1:1000; #9701), Merlin (D1D8) (1:1000; #6995), phospho-Merlin (Ser518) (1:1000; #9163), and GAPDH (1:2000; #2118), all from Cell Signaling Technology; p53 (1:500; Santa Cruz Biotechnology, sc-47698); and phospho-KAP-1 (1:1000; A700-013-T) and KAP-1 (1:1000; A300-274A-T), both from Bethyl

Laboratories. Vinculin (1:3000; Merck, V9264) and ubiquitin (P4D1) (1:1000; Cell Signaling Technology, #3936) antibodies were diluted in TBS-T with 5% non-fat milk, whereas tubulin (1:3000; Santa Cruz Biotechnology, sc-32293) was diluted in TBS-T with 0.5% BSA. For immunodetection, HRP-conjugated anti-mouse (#7076) and anti-rabbit (#7074) secondary antibodies (Cell Signaling Technology) were used at a 1:2000 dilution in TBS-T. For immunofluorescence, γH2AX (1:500; Cell Signaling Technology, #9718) and Alexa Fluor 488-conjugated anti-rabbit secondary antibody (1:2000; Invitrogen, A-11008) were diluted in TBS-T containing 0.3% BSA.

#### 3. Transfections and infections

Lentiviral production and cell infection were performed as previously described [3]. In HCT 116 knockdown experiments, infected cells were selected with 1.5 µg·mL-1 and for A549 1 µg·mL-1 puromycin for 72 h. Each experiment was performed with three different pools of infection. Infected cells were maintained for a maximum of 2 weeks after selection and then discarded and replaced with a new fresh pool of infected cells.

#### 4. Western blotting

Cells were collected in RIPA lysis buffer (50 mM Tris, pH 8; 150 mM NaCl; 1 mM EDTA; 1mM EGTA; 1.5 mM MgCl2; 20 mM β-glycerophosphate; 0.1% SDS; 0.5% sodium deoxycholate; 1 % Triton X-100) for all western blots, except for the detection of ubiquitin, for which cells were lysed in a modified lysis buffer (25 mM Tris-HCl, pH 7.4; 100 mM NaCl; 1 % Triton X-100; 5 % glycerol) supplemented with 15 mM N-ethylmaleimide (NEM) to inhibit deubiquitinating enzymes. Both buffers were supplemented with protease and phosphatase inhibitors (Merck) added prior to lysis. Protein quantification and western blotting were performed as previously described [4]. Protein was loaded onto appropriate percentage SDS-PAGE, transferred to PVDF membranes using semidry Pierce Power Blot (ThermoFisher) and blotted against different proteins via specific antibodies. Antibodies were detected by enhanced chemiluminescence (Amersham) in a LAS-3000 system (FujiFilm).

#### 5. Immunocytochemistry

Cells were grown onto SPL cell culture slides (LabClinic) prior to ionising radiation. Then, cells were fixed, permeabilised and incubated as previously described [5] with the indicated antibodies. Positive immunofluorescence was detected using a Zeiss Apotome fluorescence microscope and processed using Zen 2009 Light Edition program (Zeiss). Foci quantification was performed with CellProfiler (Broad). Images show a representative field out of 5 captured. Data shown are the average, of at least, three independent experiments.

#### 6. Comet assay

DNA fragmentation and repair was measured with the alkaline comet assay [6]. Images were acquired at 10x magnification using a Zeiss Apotome fluorescence microscope and analysed with the plugin OpenComet [7] (ImageJ) to measure tail moment (DNA% in tail × tail length). Data shown are the average of two independent experiments.

#### 7. RNA isolation, reverse transcription and real-time quantitative PCR

Total RNA extraction, cDNA synthesis, and real-time PCR were performed as previously described [8]. All primers used for the target sequences were designed with NCBI BLAST software and obtained as DNA oligonucleotides from Merck. Gene expression was analysed by RT-qPCR using the following primer pairs (forward and reverse, 5'→3'): *AXL* (GACATAGGGCTAAGGCAAGAGG and CGAGAAGGCAGGAGTTGAAGG), *CDK7* (ACTTTGGGCACACCAACTGA and TCTTGGCAGCTGACATCCAG), *AURKB* (GGGCGTCCTCTGGGCAAAGGC and CTCCTTGTAGAGCTCCCCGC), *TP53* (TCCCCTGCCATTTTGGGTTT and GCAGGCCAACTTGTTCAGTG), and *GAPDH* (TCGTGGAAGGACTCATGACCA and CAGTCTTCTGGGTGGCAGTGA). *GAPDH* was used as the reference gene for normalisation. Data shown are the average of, at least, three independent experiments performed in triplicate.

#### 8. Irradiation of 2D, 3D cultures and PDTO

Cells (2D and 3D) were irradiated by the technical staff of Radiotherapy Unit at University General Hospital of Albacete, in a Clinac Low Energy 600C linear electron accelerator from Varian (Palo Alto, CA, USA) at a dose rate of 600 cGy·min-1 in a radiation field of 40 cm x 40 cm. PDTO were irradiated using a Versa HD linear accelerator (Elekta AB, Stockholm, Sweden) at the Department of Radiation Oncology of the Ramón y Cajal University Hospital. The 24-well plates were positioned between water-equivalent slabs and irradiated using two equally weighted parallel-opposed 6 MV beams with a field size of 30 cm × 30 cm (with the gantry at 0° and 180°) at a dose rate of approximately 600 $cGy·min^{-1}$ at the sample position, to ensure a homogeneous dose across all wells.

#### 9. Clonogenic assays

Cultures (2D) were plated and the following day, cells were treated with 10 nM dubermatinib for 24 h prior to ionising radiation. Then, fresh medium was added, and cells were incubated at 37° C for 10-14 days to allow colony formation. Clonogenic assays were performed and evaluated as previously described [8,9]. Values were referred to unirradiated controls, set at 1. SF2Gy was calculated by applying a linear-quadratic model [10]. Data shown are the average of, at least, three independent experiments performed in triplicate cultures.

#### 10. Flow cytometry

For cell cycle analysis, $1.5 \cdot 10^5$ cells were seeded in 6-cm plates. Twenty-four hours later, cells were exposed to different treatments. Cell cycle was analysed 24 h after treatment and detected with propidium iodide (PI). Apoptosis, 48h after IR exposure, was detected with Annexin V-FITC (Immunostep) following the manufacturer’s instructions. Samples and data were processed in a MACSQuant Analyzer 10 (Miltenyi Biotec S.L., Pozuelo de Alarcón, Madrid, Spain). Data shown are the average of, at least, three independent experiments.

#### 11. Dose-response measurements

For dose-response assay $5 \cdot 10^3$ cells/well were seeded in 48-well plates and proliferation was analysed 24 h after treatment by an MTT-based assay as previously described [11]. Data shown are the average of three independent experiments performed in triplicate cultures.

#### 12. Cumulative cell number assay

Growth curve was performed as previously described [3]. Cells were seeded into 100 mm plates ($4 \cdot 10^5$ cells) and counted on days 3 and 6 using an automated cell counter (Bio-Rad) and under the same conditions. Data represent the average of three independent infection pools.

#### 13. Cell viability assay in 3D culture and PDTO

Three-dimensional (3D) viability assays with spheroids were performed by embedding $4 \cdot 10^3$ cells into Matrigel (Matrigel™, Corning) (0.5 mg/mL) in 96-well plates. DPBS 1X (Sigma-Aldrich, D8537) was added to cover the surrounding wells and prevent evaporation. After 24h, cells were treated with different concentrations of dubermatinib (2.5 and 5 nM) and DMSO (vehicle). Twenty-four hours later, cells were irradiated (0 and 4 Gy). Subsequently, cells grew for 120 h, and cell viability was measured using the CellTiter-Glo® 3D Cell Viability Assay (Promega) according to the manufacturer´s instructions. The luminescence was measured using the BioTek Synergy H1 Multimode Reader. Data shown are the average of at least three independent experiments performed in triplicate cultures.

For PDTO viability assays, expanded tumour organoids were released from Matrigel and embedded size-selected organoids (20-40 µm) in fresh Matrigel in 24-well plates. After 24 h of recovery, PDTO were treated with 10 nM dubernatinib or vehicle (DMSO). Twenty-four hours later, PDTO were exposed to 0 or 4 Gy of ionising radiation as described above. After irradiation, the treatment-containing medium was replaced with fresh organoid culture medium. Cell viability was assessed 96 h after irradiation using the CellTiter-Glo® 3D Cell Viability Assay (Promega) according to the manufacturer's instructions. Each experimental condition was analysed in three technical replicates.

#### 14. 3D colony formation assay

Cells were embedded in 0.75 mg/mL Matrigel in 96-well plates previously coated with 1 % agarose. The number of cells seeded was 1000 per well. After 24 h, cells were treated with different concentrations of dubermatinib (2.5, 5 nM) and vehicle (DMSO). Twenty-four hours later, cells were irradiated (0 and 4 Gy). Colonies were fixed with 9% formaldehyde solution in PBS at time points determined by the growth rate of each cell line. Images were acquired using a Zeiss Primovert Microscope Axiocam 208 followed by colony counting. Data shown are the average of, at least, three independent experiments performed in triplicate cultures.

#### 15. Transcriptomic analysis

Total RNA was extracted as mentioned above, and 1ug was used by BGI (experiment in parental HCT 116 cell line) or Novogene (experiment in HCT 116 p53 isogenic model) for mRNA-seq library construction and sequencing (20M PE150 reads per sample).

Reads were aligned to the hg38 reference human genome using STAR [12] with default parameters on the CSIC “Drago” High-Performance Computing service. Counts were obtained with featureCounts from the Rsubread (2.26) R package [13] and genes with at least 30 read counts across samples in each group were selected for differential expression analysis using DESeq2 (1.42.1) [14]. Counts were normalised by library size factors, and p-values were corrected for multiple testing using Benjamini-Hochberg method. Genes were annotated using AnnotationDbi (1.74) and org.Hs.eg.db (3.23) packages, and those with an adjusted p-value $< 0.05$ and |log2 fold change| $> 0.5$ were considered differentially expressed. Gene Set Enrichment Analysis (GSEA) and KEGG pathways overrepresentation analyses were performed to assess functional enrichment using clusterProfiler package (4.8.3).

#### 16. Computational methods

The crystallographic structures of the catalytic domains of human Aurora kinase A (UniProt ID: O14965; PDB ID: 8C14), Aurora kinase B (UniProt ID: Q96GD4; PDB ID: 4AF3), and AXL kinase (UniProt ID: P30530; PDB ID: 5U6B) were retrieved from the Research Collaboratory for Structural Bioinformatics Protein Data Bank (RCSB PDB). These crystal structures contain unresolved regions and lack side-chain coordinates for several amino acid residues. Therefore, complete structural models were generated by homology modeling using the corresponding crystal structure as the template for each protein [15]. Homology modeling was performed automatically using the SWISS-MODEL web server. The molecular docking and molecular dynamics simulation protocols have been described previously by our group [16]. Briefly, for each complex, three independent 200 ns molecular dynamics simulation replicas were run in YASARA v26.11.13 [17], and the binding energy was estimated by rescoring 2,000 snapshots per trajectory with the md_analyze.mcr macro. Because they derive from a rescoring of simulation snapshots with an implicit-solvent scoring function that does not include conformational entropy, these energies were interpreted only as a relative ranking of kinases for each compound.

#### 17. Statistical analysis

Statistical significance was evaluated by Student’s *t*-test or ANOVA using the GRAPHPAD PRISM 8.0.2 (263) software. Unless otherwise specified in the corresponding figure legends, data are presented as mean ± standard deviation (SD) of at least three independent biological replicates. The statistical significance of differences is indicated in figures by asterisks as follows: $*p < 0.05$, $**p < 0.01$ and $***p < 0.001$. Detailed descriptions of specific statistical tests and post-hoc pairwise comparisons are provided in the respective figure legends.
